# A comparative structural framework for channelrhodopsin assembly and functional tuning

**DOI:** 10.64898/2026.12.10.772807

**Authors:** Seiya Tajima, Masahiro Fukuda, Suhyang Kim, Koichiro E. Kishi, Shoko Hososhima, Takafumi Kuno, Toshiki E. Matsui, Masaya Watanabe, Hisako Ikeda, Yosuke Nishimura, Ayami Fukunaga, Yuki Oheda, Yuka Takeno, Kouki Kawakami, Tsukasa Kusakizako, Takemi Matsumoto, Akiko Oosakaya, Satoshi P. Tsunoda, Tomoko Uemura, Kehong Liu, Norimichi Nomura, So Iwata, Osamu Nureki, Susumu Yoshizawa, Hideki Kandori, Takayuki Oka, Yoon Seok Kim, Karl Deisseroth, Hideaki E. Kato

## Abstract

Channelrhodopsins are light-gated ion channels that modulate membrane potential, enabling the optical excitation or silencing of neurons and thereby forming the basis of optogenetics. Genome mining and protein engineering have expanded the scope of optogenetics by providing channelrhodopsins with diverse functional properties, including conductance, light sensitivity, absorption spectra, kinetics, and ion selectivity. However, our understanding of the structural basis of this functional diversity remains incomplete. Here, we functionally characterized 14 channelrhodopsins selected for their widespread use in optogenetics or their distinctive functional properties and determined cryo-electron microscopy structures for 10 of them. These high-resolution structures revealed both conserved and distinct architectural features, as well as lipid-binding sites that may modulate channel properties. In particular, *Sm*ChR1, a recently discovered channelrhodopsin that generates small photocurrents, forms an unusual dimer in which the two subunits swap their first transmembrane helices, with the first intracellular loop serving as a key structural determinant of domain swapping. By combining structural and spectroscopic analyses, we also identified structural determinants of blue and red shifts in absorption and leveraged these insights to engineer variants with the most blue-shifted and red-shifted absorption maxima among the cation– and anion-conducting channelrhodopsins examined, respectively. Furthermore, comparisons of the retinal Schiff base region and ion-conducting pathways provided insights into the structural basis of ion selectivity and conductance, as well as fundamental differences between channel– and pump-type rhodopsins. Our study establishes functional benchmarks for widely used optogenetic tools and elucidates the structural basis of channelrhodopsin function, providing a framework for engineering next-generation optogenetic tools for research and clinical applications.

## Introduction

Light is a fundamental environmental cue that regulates a wide range of biological processes, from the behavior of unicellular organisms to sensory perception in animals. To sense and respond to light, organisms have evolved a diverse array of photoreceptor proteins that convert light into biochemical or electrical signals. Among these photoreceptors, channelrhodopsins (ChRs) are light-gated ion channels that directly couple photon absorption to ion flux across biological membranes. Initially identified in the unicellular green alga *Chlamydomonas reinhardtii*, where they mediate light-dependent behaviors such as phototaxis^1–3^, ChRs have attracted considerable attention not only for their biological functions but also for their utility as tools for controlling cellular activity. Their ability to modulate membrane potential upon illumination laid the foundation for optogenetics, a technology that has transformed neuroscience by enabling the manipulation of genetically defined neuronal populations with high spatial and temporal precision^4–6^.

Early optogenetic studies largely relied on channelrhodopsin-2 from *C. reinhardtii* (*Cr*ChR2) and its engineered variants, including *Cr*ChR2 H134R, which exhibits enhanced steady-state photocurrents^3,7^. Early engineering efforts also produced *Cr*ChR1–*Cr*ChR2 chimeras, such as C1C2 and ChEF, with optimized variants such as oChIEF enabling reliable high-frequency neuronal stimulation^8–10^. As the applications of optogenetics diversified, increasingly sophisticated experiments demanded ChRs with distinct biophysical properties, motivating extensive efforts in genome mining and protein engineering. The development of red-shifted ChRs, such as ReaChR and its derivative bReaChES, enabled transcranial photostimulation and all-optical interrogation of long-range neural projections, respectively^11,12^. Large-scale screening of green algal ChRs also identified *Co*ChR with large photocurrents, Chronos with rapid channel kinetics, and Chrimson with a markedly red-shifted action spectrum^13^. These ChRs provided starting points for further technological advances: soma-targeted *Co*ChR enabled temporally precise single-neuron stimulation^14^, successive engineering of Chronos into ChroME and ChroME2s enabled large-scale holographic manipulation of neuronal ensembles^15,16^, and Chrimson and its derivatives enabled dual-color optogenetics and partial restoration of visual function in a blind patient^13,17^. The subsequent discovery of ChRmine, which combines large photocurrents with high light sensitivity and a red-shifted action spectrum, further extended the spatial scale of optogenetics, enabling large-scale manipulation of cortical ensembles and transcranial stimulation of deep-brain circuits^18,19^. In parallel with these advances in optogenetic excitation, the engineering of anion-conducting ChRs (ACRs), such as iChloC and iC++, and the discovery of naturally occurring ACRs, such as *Gt*ACR1/2, enabled efficient optogenetic inhibition^20–24^. More recently, the discovery of potassium-selective ChRs (KCRs), such as *Hc*KCR1/2, has provided an alternative means of optogenetic inhibition through light-induced potassium efflux^25^.

Interestingly, despite their diverse biophysical properties, ChRs share a common molecular architecture consisting of seven transmembrane helices and a retinal chromophore. The crystal structure of C1C2 provided the first atomic view of a ChR and guided subsequent ChR engineering^9,21,26,27^. Structural studies of other ChRs, including *Cr*ChR2, iC++, *Gt*ACR1, Chrimson, ChRmine, *Hc*KCRs, ChR024, and CapChR2, have since provided important insights into the molecular mechanisms of ion conduction, ion selectivity, channel gating, and spectral tuning^28–37^. Nevertheless, the structural principles underlying the functional diversity of ChRs remain incompletely understood.

Here, we systematically compared the electrophysiological properties of 14 functionally diverse ChRs and determined cryo-electron microscopy structures for 10 of them. Structural comparisons identified several notable architectural differences, including domain swapping in *Sm*ChR1, as well as lipid-binding sites of potential functional significance. By integrating structural, spectroscopic, and electrophysiological data, we uncovered additional structural principles governing spectral tuning, ion selectivity, and conductance and gained further insights into the molecular determinants of channel versus pump function in rhodopsins. Together, these findings advance our understanding of the molecular basis of ChR functional diversity and provide a framework for the rational design of optogenetic tools.

## Results

### Benchmarking 14 functionally diverse channelrhodopsins

Although numerous ChRs have been reported, differences in experimental conditions across studies can complicate direct comparisons of their functional properties. To establish functional benchmarks and uncover the molecular basis of their diversity, we selected 14 previously reported ChRs for systematic functional and structural analyses (Figure 1A). These include C1C2 and *Gt*ACR1, prototypical ChRs whose structures provided the first atomic views of cation– and anion-conducting ChRs, respectively, as well as six widely used optogenetic tools: *Cr*ChR2 H134R, bReaChES, *Co*ChR, ChroME2s, Chrimson, and ChRmine. To cover a broader range of functional properties, we also included another six ChRs with distinctive biophysical characteristics: *Cn*ChR2 with unusually slow channel closing kinetics, *Kn*ChR and *Ts*ChR with blue-shifted spectra, *Sm*ChR1 with remarkably small photocurrents, *R2*ACR_142 with large photocurrents and relatively blue-shifted spectral sensitivity among ACRs, and *A1*ACR1 with a markedly red-shifted spectrum. We characterized the electrophysiological properties of these 14 ChRs under comparable experimental conditions.

**Figure 1.**
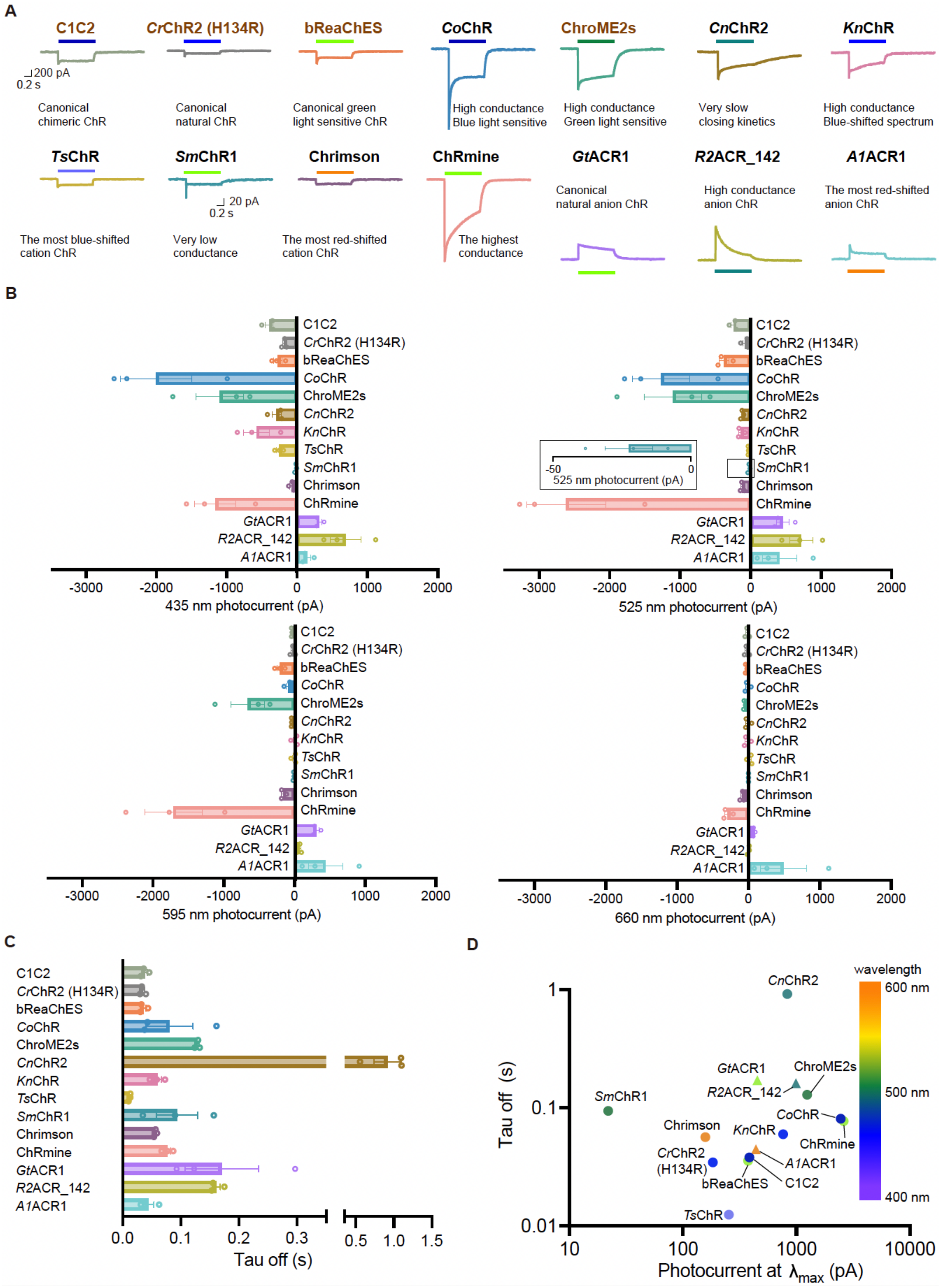
Whole-cell photocurrents and channel-closing kinetics of 14 channelrhodopsins. **(A)** Representative traces from 11 cation channelrhodopsins (CCRs) and three anion channelrhodopsins (ACRs). Colored bars mark 1-s light pulses (9 mW/mm²). The nominal wavelengths were 435 nm for *Ts*ChR, 460 nm for *Cr*ChR2 (H134R) and *Kn*ChR, 470 nm for C1C2 and *Co*ChR, 490 nm for *Cn*ChR2 and *R2*ACR_142, 500 nm for ChroME2s and *Sm*ChR1, 525 nm for bReaChES, ChRmine and *Gt*ACR1, and 595 nm for Chrimson and *A1*ACR1. Holding potentials were −70 mV for CCRs and −60 mV for ACRs. *Sm*ChR1 was recorded in ND7/23 cells and the other ChRs in HEK293A cells. The scale bars represent 0.2 s and 200 pA, except for *Sm*ChR1 (20 pA). **(B)** Signed photocurrents at four stimulation wavelengths. Peak currents are shown for all channels except *Sm*ChR1, for which the stationary current was used. The inset expands the *Sm*ChR1 response at 525 nm. Points show individual recordings and bars show means ± SEM (*n* = 3). **(C)** Time constants for monoexponential fits to current decay after light offset (tau off). Points show individual recordings and bars show means ± SEM (*n* = 3). The time axis is broken to accommodate *Cn*ChR2. **(D)** Photocurrent magnitude at the selected wavelength plotted against the closing time constant, both on logarithmic scales. Circles denote CCRs and triangles denote ACRs. Color indicates wavelength.

We first examined the photocurrent amplitudes of these ChRs upon illumination at different wavelengths (Figures 1A, 1B, and S1A). Among cation-conducting ChRs (CCRs), *Co*ChR and ChRmine generated particularly large photocurrents, with *Co*ChR exhibiting the largest response to blue light (435 nm) and ChRmine exhibiting the largest responses to green (525 nm) and orange (595 nm) light. ChroME2s also generated relatively large photocurrents over a broad wavelength range. Notably, despite the more red-shifted action spectrum of Chrimson and the more blue-shifted spectra of *Kn/Ts*ChR, ChRmine and *Co*ChR generated larger photocurrents even at 660 nm and 435 nm, respectively, highlighting the importance of considering both spectral sensitivity and photocurrent amplitude when selecting ChRs for long– and short-wavelength stimulation. Among ACRs, although *Gt*ACR1 is widely used for optogenetic inhibition, *R2*ACR_142 generated larger photocurrents in response to blue and green light. *A1*ACR1, in turn, exhibited the largest responses at longer wavelengths and retained substantial photocurrents even at 660 nm.

In contrast to these ChRs, *Sm*ChR1 generated remarkably small photocurrents, more than two orders of magnitude smaller than the largest photocurrents observed in this study. As the ion selectivity of *Sm*ChR1 had not, to our knowledge, been characterized, we measured its photocurrents under different ionic and pH conditions (Figure S1B). Replacement of Na^+^ with *N*-methyl-D-glucamine (NMDG^+^) did not significantly alter the reversal potential, whereas lowering the pH from 7.4 to 6.0 in the NMDG^+^-containing solution resulted in a substantial positive shift in the reversal potential (Figure S1C), suggesting a substantial contribution of proton permeation to *Sm*ChR1 photocurrents.

We next compared the channel closing kinetics of these ChRs (Figure 1C). The closing kinetics varied substantially among the ChRs examined, with *Ts*ChR exhibiting the fastest channel closure (∼10 ms) and *Cn*ChR2 exhibiting the slowest (∼1 s). Most of the other ChRs exhibited closing time constants ranging from several tens to approximately 200 ms. Interestingly, despite their large photocurrents, *Co*ChR and ChRmine exhibited faster channel closing kinetics than ChroME2s under our experimental conditions.

Taken together, the 14 ChRs examined in this study spanned a broad range of photocurrent amplitudes, channel closing kinetics, and spectral sensitivities (Figure 1D). Notably, there appeared to be a weak positive correlation between photocurrent amplitude and the time constant of channel closure, while *Sm*ChR1 deviated markedly from this trend.

### Comparing dimer architecture and lipid-binding sites

Having established the functional range of these ChRs, we next examined the extent of variation in their overall structures. In our previous cryo-EM study of C1C2, a Fab recognizing its extracellular N-terminal domain facilitated high-resolution structure determination^38^. We therefore grafted the N-terminal domain of C1C2 onto other ChRs to facilitate rapid structure determination of multiple ChRs using the same Fab (Figures S2 and S3A). Of the ten C1 chimeras tested, all except the *Sm*ChR1 chimera expressed well, and the electrophysiological properties of the nine chimeras were comparable to those of their respective parental ChRs (Figure S3B). For simplicity, we hereafter refer to these C1 chimeras by the names of their parental ChRs. Using this chimeric strategy with a common Fab, we readily determined high-resolution dark-state cryo-EM structures of six CCRs (bReaChES, *Co*ChR, ChroME2s, *Cn*ChR2, *Kn*ChR, and *Ts*ChR) and three ACRs (*Gt*ACR1, *R2*ACR_142, and *A1*ACR1) at resolutions ranging from 2.27 to 3.03 Å (Figures 2A, 2B, S3C, S3D and Table S1). In parallel, we reprocessed our earlier C1C2 dataset to extend the map and model to include the extracellular domain and Fab (Figure S3C and Table S1). For all ChRs, the transmembrane helices (TMs) and connecting intracellular loops (ICLs) and extracellular loops (ECLs) were well resolved, allowing us to model the entire transmembrane domain, retinal, and several water and lipid molecules. Notably, the bReaChES map reached a resolution of 2.27 Å, to our knowledge the highest resolution reported for a dimeric ChR by cryo-EM.

**Figure 2.**
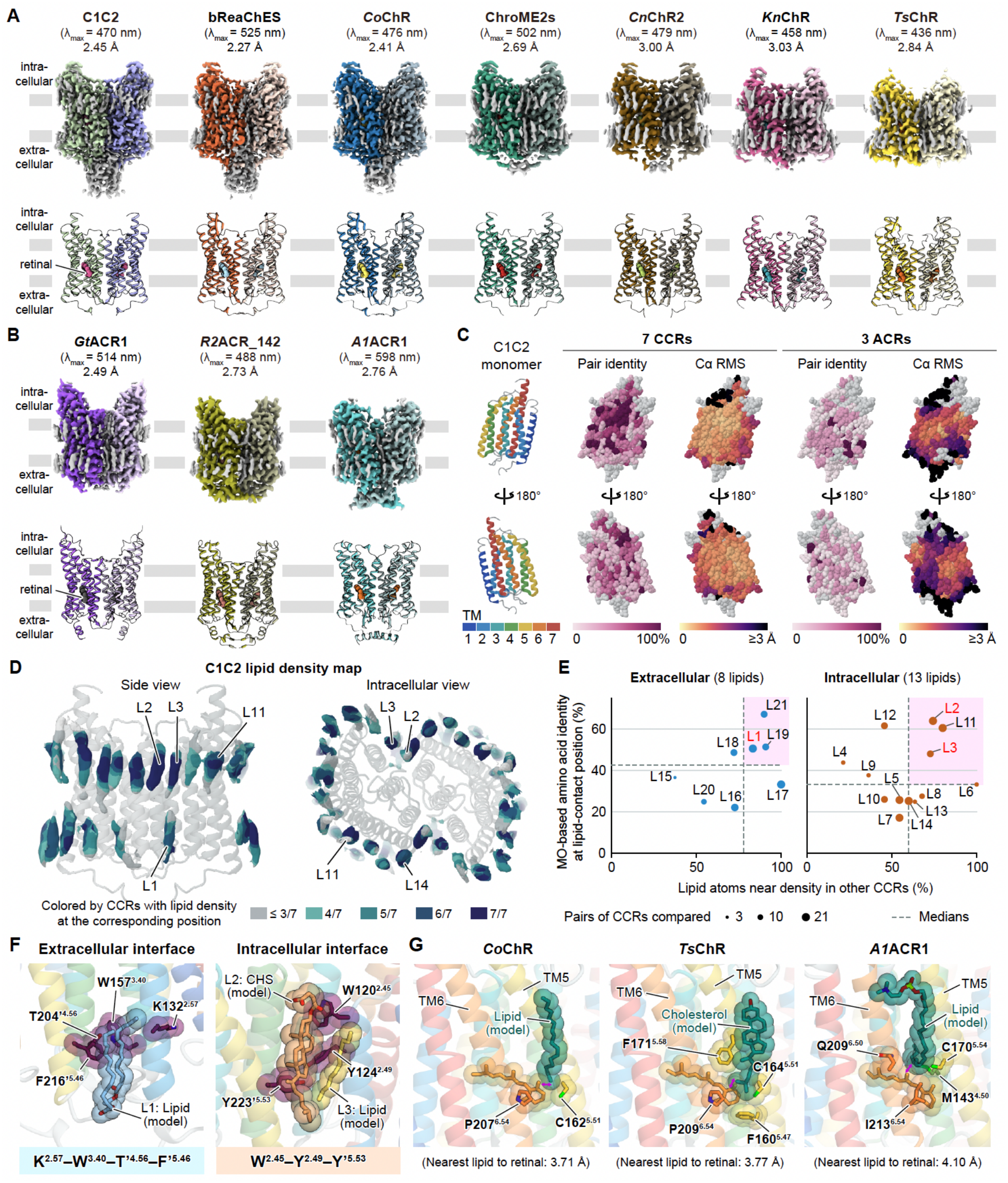
Cryo-EM structures of dimeric channelrhodopsins reveal conserved and variable lipid pockets. (**A and B**) Cryo-EM maps (top) and atomic models (bottom) of seven cation channelrhodopsins (CCRs, A) and three anion channelrhodopsins (ACRs, B), viewed parallel to the membrane. The two protomers are colored separately, and lipid-like densities are gray. The absorption maximum (λ_max_) and map resolution are given below each name. **(C)** Sequence conservation and structural variation within the CCR and ACR groups, mapped onto two opposite faces of a C1C2 monomer. Transmembrane positions were matched by microbial opsin (MO) number (Figure S2). At each MO numbered position, pink to purple indicates the percentage of pairs with identical residues. Yellow to black indicates the root-mean-square distance between paired Cα atoms after dimer superposition (scale capped at 3 Å). Transmembrane helices of C1C2 are shown with rainbow coloring as a reference. **(D)** Lipid densities at the 21 modeled sites (L1–L21) in C1C2, viewed from the side (left) and from the intracellular face (right). Color indicates how many of the seven CCRs show density at the same position in both half-maps, from gray (three or fewer) to dark blue (all seven). Labels mark sites where the surface area shared by at least six CCRs averages at least 100 Å^2^ across the two symmetry-related copies. **(E)** Comparison of lipid-binding pockets across seven CCRs. Each point represents a C1C2 lipid site in the extracellular (left) or intracellular (right) leaflet. The x-axis shows the percentage of C1C2 lipid atoms within 2 Å of a single contiguous region of density shared by at least four of the six other CCRs. The y-axis shows mean pairwise amino acid identity at positions where the side chain lies within 4.5 Å of the lipid in both members of a pair. Circle area indicates the number of pairs compared. In each plot, dashed lines mark the medians and pink shading indicates values at or above both. Red labels identify the dimer-interface sites shown in (F). **(F)** Conserved lipid-binding motifs at the CCR dimer interface, shown in C1C2. At the extracellular L1 site (left), K^2.57^ and W^3.40^ from one protomer form the KWTF (K^2.57^–W^3.40^–T^4.56^–F^5.46^) motif with T′^4.56^ and F′^5.46^ from its partner. On the intracellular side (right), a WYY (W^2.45^–Y^2.49^–Y^5.53^) motif spans L2 and L3. W^2.45^ and Y^2.49^ on TM2 contact both lipids, and Y′^5.53^ on the partner TM5 contacts L2. All motif residues are identical across the seven CCRs. Primes denote the partner protomer and superscripts give MO numbers. **(G)** Non-conserved lipid contacts near retinal. In *Co*ChR and *Ts*ChR, lipids lie close to the β-ionone ring of retinal in pockets sharing Cys^5.51^ and Pro^6.54^, whereas in *A1*ACR1, a lipid approaches the polyene chain in a pocket lined by Met^4.50^, Cys^5.54^, Gln^6.50^, and Ile^6.54^. Of the ten structures, only these three contain a modeled lipid within 4.5 Å of retinal. Side chains within 4.5 Å of retinal (orange) and 6.0 Å of the lipid (teal) are shown, with their carbon atoms and space-filling surfaces colored according to the corresponding TMs. Values below each panel indicate the shortest atom distance between the lipid and retinal.

All ten structures shared the common overall dimeric architecture, with each protomer comprising a seven-TM bundle surrounding an retinal chromophore. Structural superposition revealed a high degree of structural conservation within each group, with median Cα root-mean-square deviations (RMSDs) of 0.63 Å among the seven CCRs and 1.53 Å among the three ACRs. However, the helices aligned most closely near the center of the membrane and diverged toward their ends, particularly in TM1 and TM2 (Figure S4A), with these differences extending into the connecting ICLs and ECLs (Figure S4B). Intriguingly, sequence conservation mirrored this pattern (Figure 2C): residues near the center of the membrane were generally more conserved, whereas the helix ends and loops exhibited greater sequence variability. Consistent with this observation, higher sequence identity across aligned positions was associated with smaller local backbone displacements.

The cryo-EM maps also allowed us to compare lipids along the membrane-facing surfaces of the dimers. In C1C2, the Fab-bound cryo-EM map had revealed 21 lipid-like densities per protomer, compared with five lipids modeled in the crystal structure^9,38^. These well-defined densities suggest that the protein is not simply embedded in the lipid bilayer but forms relatively stable interactions with multiple surrounding lipids. Using the 21 lipids identified in C1C2 (designated L1–L21 in Figure S4C) as a reference, we found that their positions were conserved to varying degrees among the seven CCRs. In particular, the densities corresponding to five lipids (L1, L2, L3, L11, and L14) showed extensive overlap (Figure 2D; Methods). Further analysis revealed a weak positive relationship between lipid conservation and the sequence identity of the corresponding binding pockets: the more consistently a given lipid was observed across CCRs, the more conserved the residues forming its binding pocket tended to be (Figure 2E). Notably, L1, L2, and L3 were all located at the dimer interface, where several lipid-interacting residues were highly conserved. For example, K^2.57^ and W^3.40^ (superscripts denote MO numbering^39^) from one protomer and T^4.56^ and F^5.46^ from the other interact with lipid L1, whereas W^2.45^ and Y^2.49^ from one protomer and Y^5.53^ from the other face the two adjacent lipids L2 and L3 (Figures 2F and S4D). We therefore define two conserved lipid-binding motifs, KWTF (K^2.57^–W^3.40^–T^4.56^–F^5.46^) and WYY (W^2.45^–Y^2.49^–Y^5.53^), which may contribute to fine-tuning channel properties such as conductance and kinetics.

We next focused on lipids that were not observed in C1C2 but were observed in multiple other ChRs. Several lipids were observed in only one or two CCRs, whereas only three lipids were shared by at least three CCRs. Of particular interest was a lipid located in close proximity to the retinal chromophore. In *Co*ChR, *Ts*ChR, and *A1*ACR1, a lipid is inserted into the lateral opening between TM5 and TM6 and approaches the β-ionone ring in *Co*ChR and *Ts*ChR and the polyene chain in *A1*ACR1 (Figure 2G). Consequently, the distances between the chromophore and the lipid are unusually short in these ChRs (3.71 Å in *Co*ChR, 3.77 Å in *Ts*ChR, and 4.10 Å in *A1*ACR1) compared with those in other ChRs (Figure S4E), suggesting that a bound lipid could influence retinal photoisomerization efficiency or spectral tuning.

Together, these structures reveal a common dimer architecture with conserved lipid-binding sites that may modulate ChR properties.

### *Sm*ChR1 forms a domain-swapped dimer

Unlike the other ChRs, *Sm*ChR1 did not tolerate grafting of the N-terminal domain of C1C2. After extensive optimization of the expression and purification conditions, however, we succeeded in determining its dark-state cryo-EM structure with bound all-*trans* retinal (ATR) at a resolution of 2.81 Å (Figures 3A and S5A and Table S1). To our surprise, the structure of *Sm*ChR1 was markedly different from those of the other ChRs, particularly in the arrangement of TM1 (Figure 3B). Rather than packing against the other six transmembrane helices of the same polypeptide chain, TM1 extended toward the neighboring protomer and occupied the position normally occupied by its TM1. Thus, the two protomers exchanged their TM1 helices to form two seven-transmembrane rhodopsin folds, each consisting of TM2–TM7 from one protomer and TM1 from the other (Figures 3B, 3C, and S5B). To our knowledge, this represents the first example of domain swapping in a ChR. As a consequence of this unusual helix arrangement, the dimer interface of *Sm*ChR1 was formed primarily by TM1, TM2, and TM7, rather than by TM3 and TM4 as in the conventional ChR dimer (Figures 3B and 3D).

**Figure 3.**
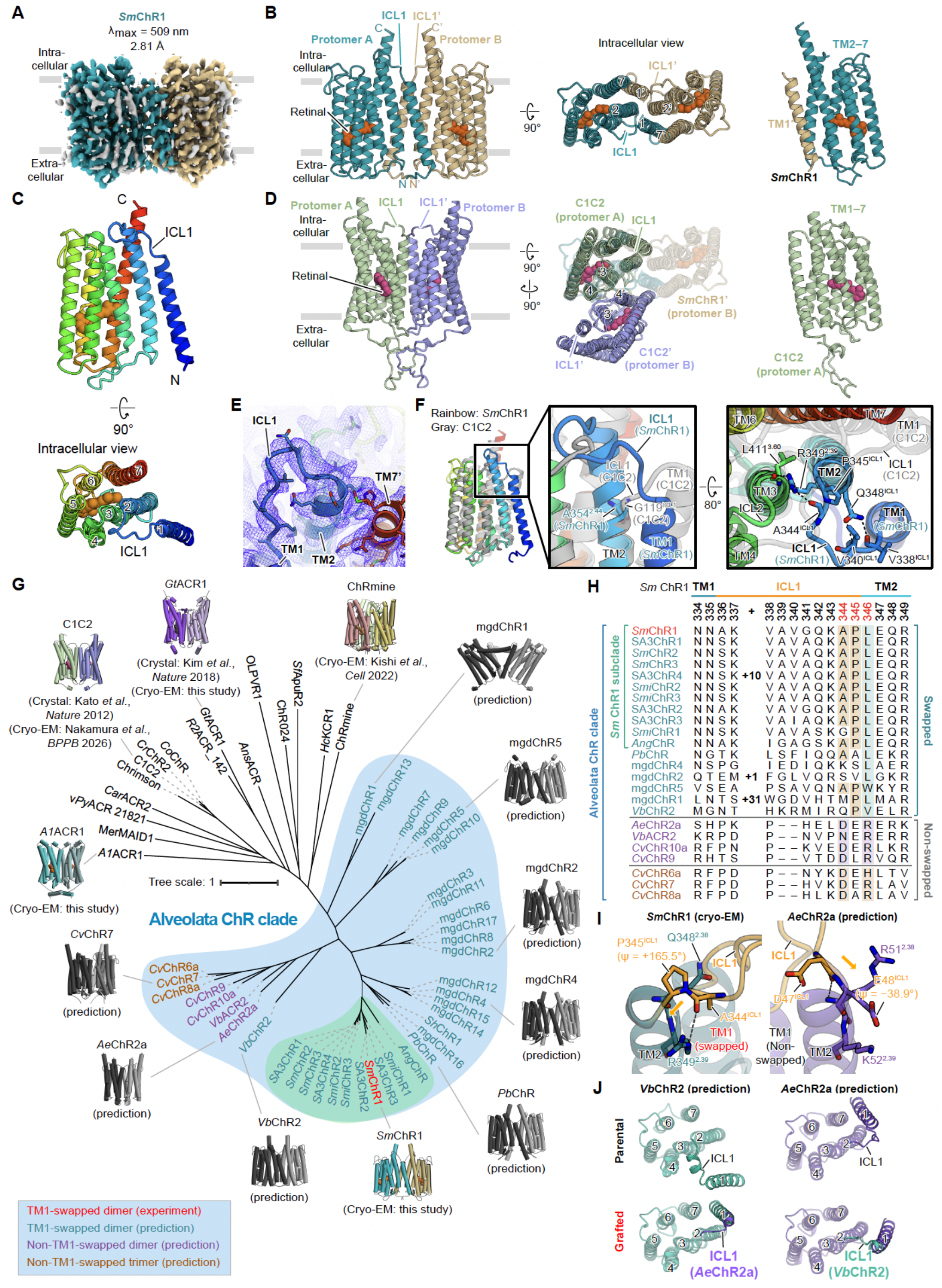
The TM1-swapped *Sm*ChR1 dimer and ICL1 conformations in Alveolata channelrhodopsins. **(A)** Cryo-EM map of the *Sm*ChR1 dimer (2.81 Å, *λ*_max_ = 509 nm), viewed parallel to the membrane. The two chains are colored in deep teal and khaki. The lipid-like density is shown in gray. **(B)** Side view of the *Sm*ChR1 dimer (left), view from the intracellular side (middle), and one seven-helix bundle (right). Each bundle comprises TM2–TM7 from one chain and TM1′ from its partner. Primes denote the partner chain. Retinal is shown in orange color. **(C)** A protomer structure of *Sm*ChR1, viewed from the side (top) and the intracellular face (bottom), colored from blue at the N terminus to red at the C terminus. The first intracellular loop (ICL1) connects TM1 to TM2. **(D)** Side view of the C1C2 dimer (left), intracellular view of C1C2 superposed on *Sm*ChR1 (middle), and the seven-helix bundle formed by one C1C2 protomer (right). Alignment on TM2–TM7 of one chain shows the different positions of the partner bundles. *Sm*ChR1 is shown in translucent colors. **(E)** Cryo-EM density around ICL1 in *Sm*ChR1. The backbone can be traced from the intracellular end of TM1 to TM2 of the same chain in the neighboring bundle. **(F)** Superposition of *Sm*ChR1 (rainbow) and C1C2 (gray) around the TM1–ICL1–TM2 region. The enlarged views show the extended intracellular end of TM2 and the turn at Ala344–Pro345 in *Sm*ChR1. The Ala344 backbone carbonyl points toward the Arg349 side chain in *Sm*ChR1. Black dashed lines mark potential hydrogen bonds (≤3.5 Å). **(G)** Phylogeny of Alveolata channelrhodopsins and selected reference ChRs. Blue shading marks the Alveolata ChR clade and green shading the *Sm*ChR1 subclade. Within the Alveolata ChR clade, red marks the experimentally observed TM1-swapped dimer of *Sm*ChR1, teal marks predicted TM1-swapped dimers, purple marks predicted dimers with TM1 in its own bundle, and brown marks candidate trimers. Representative experimental structures are in color and models are in gray. **(H)** Alignment of the TM1–ICL1–TM2 junction in the *Sm*ChR1 subclade and selected other Alveolata ChRs. Numbers above the alignment refer to *Sm*ChR1 residues 334–349. Numbers preceded by a plus sign give the lengths of insertions omitted from the display. The extended alignment is shown in Figure S5D. **(I)** The ICL1–TM2 junction in the *Sm*ChR1 cryo-EM structure (left) and an AlphaFold 3 (AF3) model of *Ae*ChR2a (right). The backbone ψ angle is +165.5° at *Sm*ChR1 Pro345 and −38.9° at the equivalent *Ae*ChR2a residue, Glu48. The two loop conformations direct TM1 toward the partner bundle in *Sm*ChR1 and toward its own bundle in *Ae*ChR2a. **(J)** TM1 placement in AF3 models of *Vb*ChR2 and *Ae*ChR2a before and after reciprocal ICL1 region grafts. Intracellular views show one chain from each parental dimer model (top) and from each grafted dimer model (bottom). The donor segment is purple for *Ae*ChR2a and emerald green for *Vb*ChR2. In the graft models shown, TM1 packs against its own bundle in *Vb*ChR2 carrying the *Ae*ChR2a segment and projects away from its own bundle in *Ae*ChR2a carrying the *Vb*ChR2 segment.

In conventional ChRs, the ion-conducting pathway is formed primarily by TM1, TM2, TM3, and TM7 of a single protomer^9,40^. In *Sm*ChR1, however, domain swapping results in an unusual arrangement in which both protomers contribute directly to each putative ion-conducting pathway. The swapped TM1 was accommodated by TM2 and TM7 of the neighboring protomer primarily through hydrophobic packing (Figure S5C, left). Despite these hydrophobic interactions between the helices, the interior of the four-helix bundle exhibited a hydrophilic environment with several well-resolved water molecules (Figure S5C, right). Thus, although *Sm*ChR1 assembles its transmembrane helices in a fundamentally different manner, the basic architecture of the ion-conducting pathway appears to be preserved, with ions and water likely passing through the interior of the bundle formed by TM1, TM2, TM3, and TM7, as discussed in more detail below.

The exchange of TM1 between protomers was made possible by an unusual conformation of ICL1, which connects TM1 and TM2. The cryo-EM density for ICL1 was well resolved, allowing us to unambiguously trace its distinctive trajectory (Figure 3E). The unusual conformation of ICL1 was stabilized by an extensive hydrogen-bonding network involving V338^ICL1^, V340^ICL1^, Q348^ICL1^, R349^2.39^, and L411^3.60^ (Figure 3F). In addition, comparison with C1C2 revealed that *Sm*ChR1 possesses a considerably elongated intracellular end of TM2 (Figure 3F). Together, these structural features allow ICL1 to extend toward the neighboring protomer and position TM1 within its transmembrane helical bundle.

To analyze whether this unusual mode of assembly is unique to *Sm*ChR1, we generated structural predictions for other members of the Alveolata ChR clade, to which *Sm*ChR1 belongs (Figure 3G). Interestingly, many ChRs within this clade were predicted to form TM1-swapped dimers, whereas others were predicted to form dimers or trimers without TM1 swapping. Sequence comparisons revealed characteristic differences in ICL1 between the predicted TM1-swapped and non-swapped ChRs (Figures 3H and S5D). In particular, structural comparisons suggested that the residues corresponding to A344^ICL1^ and P345^ICL1^ of *Sm*ChR1 play a key role in determining the direction in which ICL1 extends and, consequently, whether TM1 is accommodated within the same or the neighboring protomer (Figure 3I).

To further assess the role of ICL1 in determining the mode of assembly, we focused on two phylogenetically closely related ChRs, *Vb*ChR2 and *Ae*ChR2a, which were predicted to form TM1-swapped and non-swapped dimers, respectively (Figure 3G). We reciprocally exchanged, *in silico,* segments spanning the ICL1–TM2 junction encompassing the residues corresponding to A344^ICL1^ and P345^ICL1^ of *Sm*ChR1. In a subset of the models generated by AlphaFold 3, introduction of the *Ae*ChR2a-derived segment into *Vb*ChR2 disrupted TM1 swapping, allowing a single polypeptide chain to adopt the canonical rhodopsin fold, whereas the reciprocal substitution in *Ae*ChR2a redirected TM1 away from its own helical bundle and toward that of the partner chain (Figure 3J). These results suggest that evolutionary changes in ICL1 and the intracellular end of TM2 have diversified the modes of dimer assembly within the Alveolata ChR clade, giving rise to an unusual molecular architecture in which each rhodopsin fold is formed by two distinct polypeptide chains.

### Structural basis for blue– and red-shifted absorption in *Ts/Kn*ChR and *A1*ACR1

One of the key properties of ChRs is their absorption spectrum. The absorption maxima of rhodopsins are thought to be governed primarily by three structural factors: the polarity of residues surrounding the retinal chromophore, the distance between the retinal Schiff base (RSB) and its counterions, and the planarity of retinal^26,39,41,42^. To further understand the molecular mechanisms of spectral tuning in ChRs, we focused on *Kn*ChR and *Ts*ChR, two of the most blue-shifted naturally occurring CCRs, and *A1*ACR1, one of the most red-shifted naturally occurring ACRs reported to date (Figures 4 and S6–S8).

**Figure 4.**
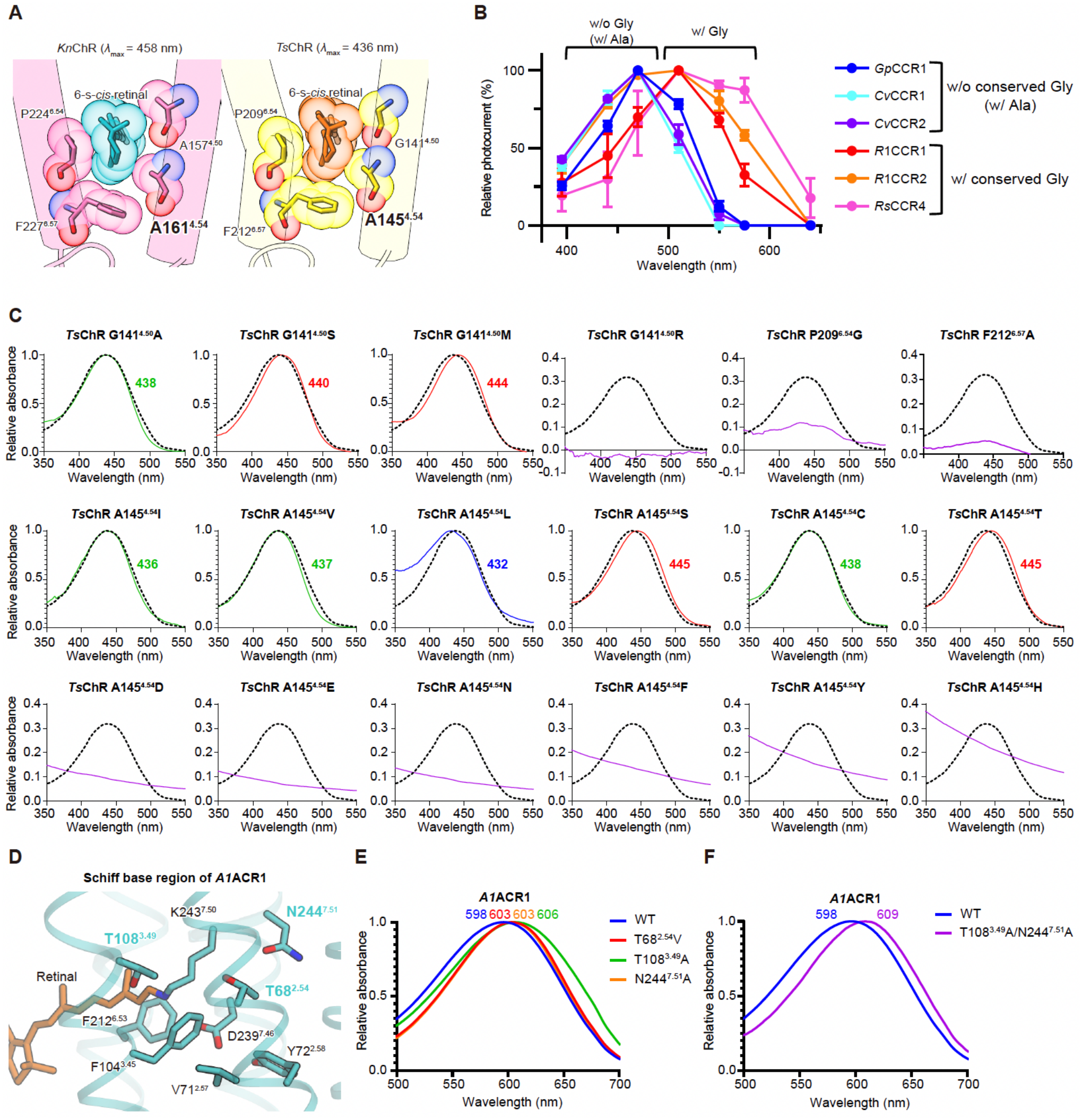
Retinal-pocket substitutions and spectral shifts in channelrhodopsins. **(A)** Residues around the β-ionone ring of 6-s-*cis* retinal in *Kn*ChR and *Ts*ChR. Both proteins have alanine at MO position 4.54. Their absorption maxima are 458 and 436 nm, respectively. **(B)** Action spectra of six candidate ChRs measured as relative photocurrent. Each curve is scaled to its largest measured response. Symbols show measurements at the sampled wavelengths. The blue, cyan and purple curves peak at shorter wavelengths than the red, orange and pink curves. **(C)** Absorption spectra of purified *Ts*ChR variants at positions 4.50, 6.54, 6.57 and 4.54. Dotted black curves show the wild-type reference. Colored numbers give variant peak wavelengths in nanometers. Purple traces lack a distinct retinal-band maximum under these conditions. *Ts*ChR A145L peaks at 432 nm. **(D)** The *A1*ACR1 retinal Schiff base and surrounding residues. T68^2.54^, T108^3.49^, and N244^7.51^ mark the three sites tested in (E) and (F). **(E and F)** Absorption spectra of wild-type *A1*ACR1 and the T68^2.54^V, T108^3.49^A and N244^7.51^A single mutants (E), and of wild type and the T108^3.49^A/N244^7.51^A double mutant (F). Numbers above the curves are peak wavelengths in nanometers.

Although both *Kn*ChR and *Ts*ChR are blue-shifted, their absorption maxima are 22 nm apart (458 and 436 nm, respectively; Figure S6). To understand the origin of this difference, we compared 22 residues surrounding the retinal chromophore, most of which were conserved in both sequence and conformation among dimeric CCRs (Figures S7A and S7B). We initially focused on position 5.51, since *Kn*ChR possesses a nonpolar valine (V180^5.51^), whereas *Ts*ChR possesses a more polar cysteine (C164^5.51^). Unexpectedly, reciprocal substitutions at this position had little effect on their absorption maxima (455 and 436 nm for *Kn*ChR V180^5.51^C and *Ts*ChR C164^5.51^V, respectively; Figure S6).

We therefore compared the local environments surrounding the RSB, which were largely similar between *Kn*ChR and *Ts*ChR except at positions 2.58 and 6.53 (Figures S8A and S8B). In *Kn*ChR, tyrosine residues at both positions form hydrogen bonds with the TM7 counterion D250^7.46^, orienting its two carboxyl oxygens toward the tyrosine residues. In *Ts*ChR, where these positions are occupied by Ile and Phe, respectively, the corresponding counterion D235^7.46^ instead forms a direct hydrogen bond with the RSB. Given that a shorter distance between the RSB and its counterion generally favors blue-shifted absorption, we hypothesized that these distinct hydrogen-bonding networks contribute to the difference in absorption maxima between the two ChRs by altering the position of the TM7 counterion. Indeed, introducing a tyrosine at position 2.58 of *Ts*ChR (I76^2.58^Y) induced a 9-nm red shift (445 nm), whereas the F208^6.53^Y mutation had little effect (437 nm). Conversely, the Y91^2.58^I mutation in *Kn*ChR induced a 7-nm blue shift (Figure S6). These results strongly suggest that hydrogen bonding with the residue at position 2.58 constrains the position and orientation of the TM7 counterion, keeping it farther from the RSB and disfavoring direct hydrogen bonding with the RSB. In the absence of this constraint, the counterion can approach and directly hydrogen-bond with the RSB, favoring blue-shifted absorption.

We next turned our attention to retinal conformation, another major factor contributing to the blue-shifted absorption of *Kn*ChR and *Ts*ChR. As suggested by previous structural studies, retinal in both ChRs adopts a twisted 6-s-*cis* conformation^43^ (Figure 4A). Among the four residues surrounding the β-ionone ring (positions 4.50, 4.54, 6.54, and 6.57), the residue at position 4.54 is thought to play a particularly important role in determining retinal conformation. The presence of glycine or alanine at this position has been proposed to favor the 6-s-*trans* or 6-s-*cis* conformation, respectively, a mechanism referred to as the non-G rule^35^. However, how broadly this rule applies to ChRs remains largely unexplored. We therefore examined its applicability through two complementary approaches: genome mining and protein engineering.

We first searched our in-house microbial genome database for genes encoding uncharacterized ChRs with a non-glycine residue at position 4.54 and their closely related glycine-containing counterparts. Of the six candidates identified, all three ChRs with alanine at position 4.54 (*Gp*CCR1, *Cv*CCR1, and *Cv*CCR2) exhibited blue-shifted action spectra relative to those of their glycine-containing counterparts (*R1*CCR1, *R1*CCR2, and *Rs*CCR4), consistent with the non-G rule (Figure 4B). These findings support the broad applicability of the non-G rule to naturally occurring ChRs.

We then explored whether altering the shape of the β-ionone ring-binding pocket could further tune the absorption spectra of *Kn*ChR and *Ts*ChR (Figures 4C and S6). Mutagenesis at position 4.50 revealed that retinal binding was retained upon substitution with various residues, except for certain charged residues such as Asp and Arg. Interestingly, the effects of identical substitutions were different in the two ChRs: substitutions with Ser or Met induced slight red shifts in *Ts*ChR but slight blue shifts in *Kn*ChR, suggesting that even subtle structural differences between their otherwise similar retinal-binding pockets can affect spectral tuning. In contrast, all substitutions examined at positions 6.54 and 6.57 markedly impaired retinal incorporation. Particularly noteworthy was the effect of the proline-to-glycine substitution at position 6.54, which impaired retinal incorporation rather than inducing the red shift reported for other rhodopsins^44–46^. This observation suggests that the proline-to-glycine spectral tuning switch may not be applicable to rhodopsins accommodating 6-s-*cis* retinal.

Finally, we systematically substituted the alanine at position 4.54 of *Kn*ChR and *Ts*ChR with various amino acids (Figures 4C and S6). As expected, substitutions with charged or relatively bulky residues, such as Asn, Glu, His, Phe, Tyr, and Asp, markedly impaired retinal incorporation, whereas Ile, Val, Leu, Ser, Cys, and Thr were compatible with retinal binding. Notably, the *Ts*ChR A145^4.54^L mutant exhibited an absorption maximum of 432 nm (Figure 4C). Although *Kn*ChR I129^3.53^Q was previously reported to exhibit an action spectrum peaking at approximately 420 nm^43^, the absorption maximum of the purified mutant was 447 nm in our measurements (Figure S6). Introducing the corresponding mutation into *Ts*ChR did not induce a blue shift either. Thus, to our knowledge, *Ts*ChR A145^4.54^L exhibits the shortest absorption maximum reported for a CCR variant to date.

Having examined the structural determinants of blue-shifted absorption, we next explored the molecular basis of red-shifted absorption in *A1*ACR1 (Figures 4D–4F and S6). The retinal-binding pocket of *A1*ACR1 appeared to be well optimized for long-wavelength absorption, as many substitutions within the pocket induced blue shifts (Figure S6). Nevertheless, several polar residues remained in the vicinity of the RSB. We therefore sought to further red-shift *A1*ACR1 by introducing nonpolar residues at three positions (2.54, 3.49, and 7.51) surrounding the RSB (Figure 4D). As expected, the T68^2.54^V, T108^3.49^A, and N244^7.51^A mutants all exhibited red shifts of 5–8 nm relative to the wild type (598 nm), with the effect of T108^3.49^A being consistent with previous findings^45^ (Figure 4E). To achieve a further red shift, we tested combinations of these mutations and found that the T108^3.49^A/N244^7.51^A double mutant exhibited an absorption maximum of 609 nm (Figure 4F), which, to our knowledge, is the longest absorption maximum reported for an ACR variant to date.

Together, our analyses extend the known principles of spectral tuning in ChRs by revealing additional roles of the steric and electrostatic environments surrounding retinal. Exploiting these principles at opposite ends of the retinal chromophore allowed us to further extend the absorption wavelength range of CCRs and ACRs.

### Structural features of ion-conducting pathways in ChRs

To analyze the structural basis of ion conduction and selectivity in ChRs, we visualized their putative ion-conducting pathways (Figure 5A). All ChRs examined contained internal cavities sufficiently large to accommodate water molecules, consistent with previous observations that channel-type rhodopsins generally possess larger internal cavities than pump-type rhodopsins^33,47^. Comparison of these cavities revealed that both CCRs and ACRs possessed a central constriction site (CCS) near the retinal Schiff base (RSB). While conventional dimeric CCRs also possessed an intracellular constriction site (ICS) at a conserved position, the presence and location of extracellular constriction sites (ECSs) varied among them. In contrast, no consistent pattern of intracellular or extracellular constriction sites was observed among ACRs.

**Figure 5.**
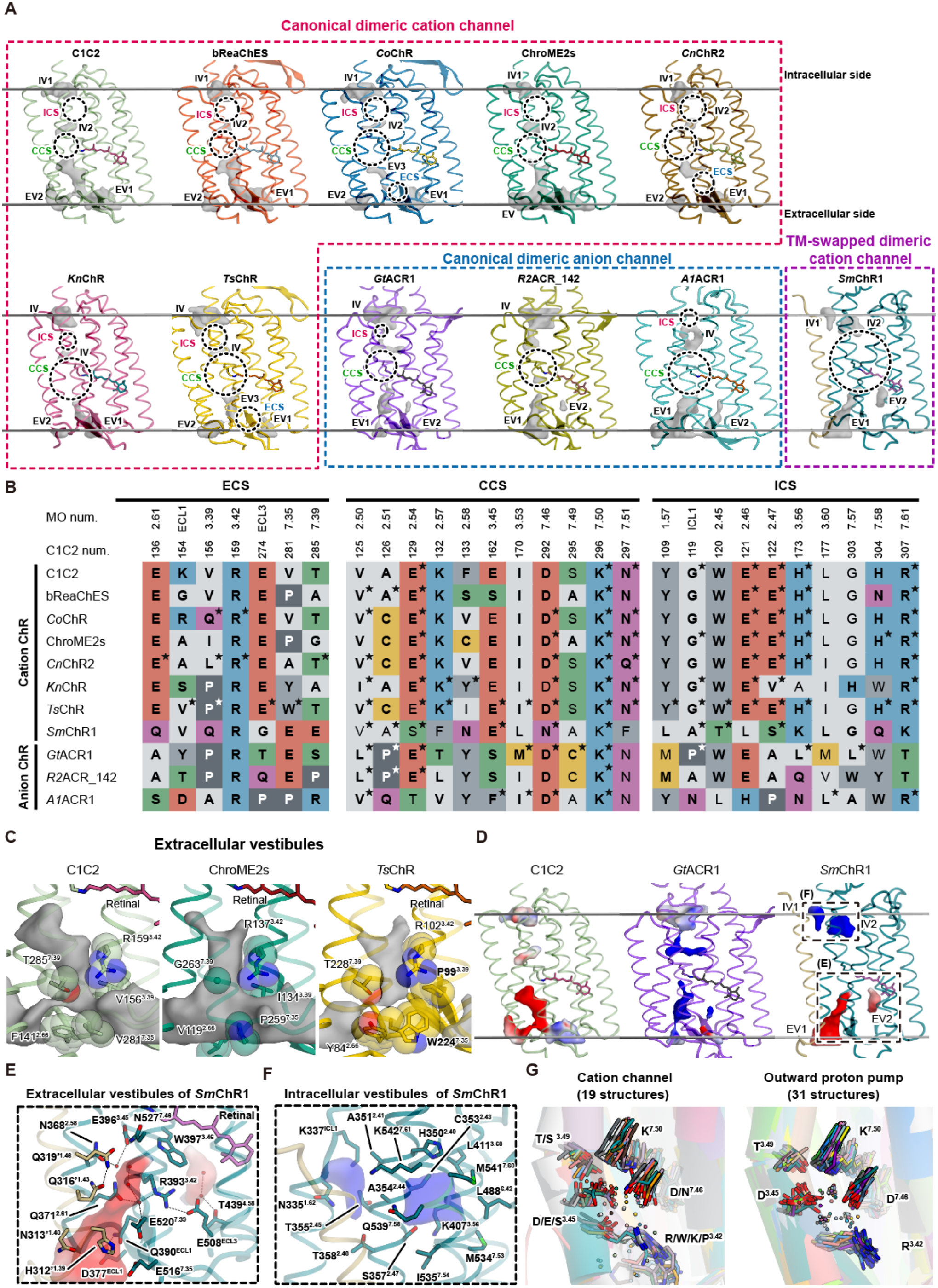
Cavities and constrictions along putative ion pathways in dark-state channelrhodopsins. **(A)** HOLLOW-calculated cavities in seven canonical dimeric CCRs, three ACRs and TM1-swapped *Sm*ChR1. Horizontal lines mark the membrane boundaries. EV and IV denote extracellular and intracellular vestibules. ECS, CCS and ICS indicate extracellular, central and intracellular constriction sites, respectively, where assigned. **(B)** Residues bordering the three constriction regions in the 11 structures. Columns give the MO position or loop and the corresponding C1C2 residue number. Asterisks mark residues assigned to a constriction. Bold type identifies residues within 4 Å of the pore. **(C)** Extracellular vestibules of C1C2, ChroME2s and *Ts*ChR. Gray surfaces show the cavities. Residues near their junction illustrate differences in vestibule connectivity. **(D)** Electrostatic potential on cavity surfaces in C1C2, *Gt*ACR1 and *Sm*ChR1. Red denotes negative potential and blue denotes positive potential (display range, −15 to +15 kT/e). Boxes identify the regions enlarged in (E) and (F). **(E and F)** *Sm*ChR1 residues around the extracellular (E) and intracellular (F) vestibules. Primes identify residues from the partner chain. The surfaces use the color scale in (D). **(G)** Superpositions of the retinal Schiff base environments in 19 CCR structures and 31 outward proton-pump structures. Labels identify residue types at selected equivalent positions. Spheres mark modeled waters.

We first examined the conserved ICS in conventional dimeric CCRs (Figures 5B and S9). In most of these CCRs, the side chain of R^7.61^ pointed toward the protein interior and formed hydrogen bonds with E^2.46^ and E^2.47^. Together with the conserved H^3.56^, these residues constricted the ion-conducting pathway. Intriguingly, although *Kn*ChR possesses an alanine at position 3.56, the side chain of H^7.57^ occupied a spatial position similar to that of H^3.56^ in other CCRs. The functional importance of these residues is supported by previous mutational studies targeting positions 2.46, 2.47, and 3.56^7,13,48,49^. These observations suggest that conservation of the spatial arrangement of acidic and basic residues, rather than strict conservation of residue identities at individual sequence positions, underlies the conserved architecture of the ICS in conventional dimeric CCRs. In contrast, such a conserved interaction network was absent in ACRs, where smaller side chains at the corresponding positions allowed the intracellular cavities to extend deeper into the protein interior (Figure S10A).

We next focused on the CCS near the RSB, which was observed in both CCRs and ACRs (Figures 5B, S9, and S10A). Although the residues forming the CCS were less conserved than those forming the ICS, E^2.54^ and the Schiff base-forming K^7.50^ contributed to the constriction in most dimeric CCRs. Notably, this region encompasses several residues previously implicated in the regulation of Na^+^ and Ca^2+^ permeability and the conversion of CCRs into ACRs^20,21,50,51^. Indeed, mutations that alter ion selectivity in one CCR have been shown to exert similar effects in other dimeric CCRs^51,52^. The structural conservation of this region may thus explain the transferability of these mutations among dimeric CCRs.

In contrast to the ICS and CCS, the extracellular portion of the ion-conducting pathway exhibited greater structural diversity among CCRs. A notable example was ChroME2s, in which the two major extracellular vestibules (EVs), separated by the side chains of residues at positions 7.35, 7.39, and 2.66 in other CCRs, formed a single continuous cavity owing to the presence of Pro, Gly, and Val at these positions, respectively (Figure 5C). This structural feature may contribute to the large photocurrents of ChroME2s. Comparison of the electrostatic potentials along the ion-conducting pathways further revealed that the potentials were generally negative in the EVs of CCRs but tended to be positive in those of ACRs, consistent with their respective preferences for cations and anions (Figures 5D and S10B). Thus, despite sharing a common architecture for ion conduction, ChRs exhibit considerable diversity in both the shape and electrostatic environment of their ion-conducting pathways.

We then examined the ion-conducting pathway of *Sm*ChR1, which exhibits both an unusual dimeric architecture and remarkably small photocurrents. Despite TM1 domain swapping, *Sm*ChR1 retained the basic architecture of the ion-conducting pathway, with intracellular and extracellular cavities separated by a constriction near the RSB (Figure S10A). Interestingly, whereas its EVs exhibited negative electrostatic potentials, its intracellular vestibules (IVs) exhibited markedly positive potentials (Figure 5D). On the extracellular side, while an asparagine (N527^7.46^) occupied the position corresponding to the TM7 counterion, acidic residues such as E508 in ECL3 and E520^7.39^ lined the EVs. In addition, R393^3.42^ formed a salt bridge with E508^ECL3^, positioning its positive charge away from the main ion-conducting pathway. Together, these features likely account for the negative electrostatic potentials of the EVs (Figure 5E). On the intracellular side, however, the electrostatic interaction network observed in conventional dimeric CCRs was absent, and positively charged residues, including K407^3.56^ and K542^7.61^, instead lined the IVs, contributing to their positive electrostatic potentials (Figure 5F). This electrostatic environment may disfavor cation permeation, thereby partly accounting for the remarkably small photocurrents of *Sm*ChR1.

Finally, we examined the local environment of the RSB, which not only plays a central role in the photochemistry of microbial rhodopsins but also lies at the center of the ion-conducting pathway in ChRs and contributes to the formation of the CCS. To assess the extent of structural conservation in this region, we compared the RSB environments of 19 CCR structures, using 31 structures of outward proton-pumping rhodopsins as a reference (Figure 5G). Interestingly, the RSB environments were much less conserved among CCRs than among proton pumps. Whereas the spatial arrangement of the RSB counterions and their associated water molecules was well conserved among proton pumps, CCRs exhibited considerable diversity in the identities and orientations of the surrounding residues and the positions of water molecules. Taken together with the larger internal cavities observed in dark-state ChRs, these observations may reflect a fundamental difference in the structural requirements for channel and pump functions. Whereas outward proton pumps typically transport one proton unidirectionally per photocycle through a series of proton-transfer reactions, ChRs can conduct multiple ions through a pathway that opens upon photoactivation. Thus, while directional proton transport likely requires a precisely arranged hydrogen-bonding network, ion conduction through an open pore may impose fewer structural constraints on the RSB environment, thereby facilitating the evolution of diverse functional properties in ChRs.

## Discussion

Through systematic functional and structural analyses of diverse ChRs, we identified conserved and divergent structural features that may underlie their functional diversity. Beyond the chromophore-binding pockets and ion-conducting pathways, our findings highlight two relatively unexplored aspects of ChR biology: interactions with surrounding lipids and diversity in oligomeric assembly.

Structural and computational studies of membrane proteins such as GPCRs have identified conserved lipid-binding motifs and revealed how specific lipids modulate protein stability, conformational dynamics, and signaling properties^53–55^. Although the lipid environment is known to influence the photocycle kinetics and ion transport properties of ChRs and proton-pumping rhodopsins^56–59^, the conservation of specific lipid–protein interactions across diverse ChRs has remained largely unexplored. Our identification of conserved lipid-binding sites and motifs, particularly at the dimer interface, raises the possibility that specific lipids contribute to fine-tuning ChR function. One factor that may have limited previous investigations is the difficulty of resolving protein-associated lipids in crystal structures. Indeed, whereas only five lipids per protomer were modeled in the 2.3-Å crystal structure of C1C2, 21 lipids or lipid fragments per protomer could be modeled in its 2.45-Å cryo-EM structure^9,38^. With the increasing application of cryo-EM to microbial rhodopsins, we anticipate that the roles of specific lipids in regulating ChR function will become increasingly apparent.

Another notable finding is the TM1-swapped architecture of *Sm*ChR1, which, to our knowledge, represents the first experimentally determined example of domain swapping in a naturally occurring rhodopsin. In many tetrameric TRP channels, the S1–S4 domain of one subunit interacts with the S5–S6 pore domain of an adjacent subunit, an arrangement implicated in coupling conformational changes between subunits during gating^60–62^. Unlike these channels, conventional ChRs possess an individual ion-conducting pore within each protomer, and recent single-channel recordings of *Hc*KCR1 suggest that the protomers within a trimer operate independently^63^. In *Sm*ChR1, however, TM1 swapping creates a more intimate association between the two subunits, potentially facilitating intersubunit communication and cooperative gating of the two pores. Although the small photocurrents of SmChR1 make direct investigation of this possibility challenging, screening related homologs or engineering SmChR1 to obtain channels with larger unitary currents may enable future studies to test this hypothesis.

Beyond TM1 swapping, our structural predictions suggest further diversity in the modes of assembly among Alveolata ChRs. For example, the elongated helical segment connecting TM1 and TM2 in *mgd*ChR1 appears to give rise to a markedly bent dimeric architecture (Figure 3G). This architecture is reminiscent of the V-shaped dimers of mitochondrial F-type ATP synthases, which localize to and shape highly curved regions of the inner mitochondrial membrane^64–66^. It is tempting to speculate that these ChRs may preferentially localize to curved membrane regions in their native hosts, a possibility that awaits experimental investigation.

Together, our findings illustrate how a common rhodopsin fold can give rise to diverse molecular architectures and channel properties, providing a framework for understanding the evolution of ChRs and harnessing their molecular diversity to develop next-generation optogenetic tools.

## Methods

### Cell culture and transfection for electrophysiology

Measurements of all ChRs shown in Fig. 1, except for *Sm*ChR1, were carried out using HEK293A cells. HEK293A cells were grown in Dulbecco’s modified Eagle’s medium (DMEM, Nacalai tesque) supplemented with 10% fetal bovine serum (FBS, Sigma-Aldrich) under a 5% CO_2_ atmosphere at 37°C. HEK293A cells were seeded onto a collagen-coated 12-mm coverslips (4912-010, IWAKI) placing in a 4-well cell culture plate (30004, SPL Life Sciences). The expression plasmids (pCDNA3.1(+) vectors encoding C-terminus Kir membrane trafficking signal, mEYFP, ER-export signal fused each ChRs) were transfected in HEK293A cells using Lipofectamine 3000 solution (Thermo Fisher Scientific). Measurement of *Sm*ChR1 was carried out using ND7/23 cells. For the data shown in Fig. 1, ND7/23 cells were cultured and transfected following the same protocols as those described above for HEK293A cells. For the data of *Sm*ChR1 shown in Figs. S1B and S1C, the expression plasmids (pCDNA3.1(+) vectors encoding C-terminus P2A, mEYFP fused *Sm*ChR1 (304-556)) were transfected in ND7/23 cells using Lipofectamine 3000 solution (Thermo Fisher Scientific).

### Electrophysiology

For the data shown in Fig. 1, HEK293A cells or ND7/23 cells transfected with pcDNA3.1(+) plasmids were placed in a 295-305 mOsm extracellular solution (140 mM NaCl, 4 mM KCl, 2 mM CaCl_2_, 2 mM MgCl_2_, 10 mM HEPES pH 7.4, and 5 mM glucose). Borosilicate patch pipettes (Harvard Apparatus) with resistance of 2-4 MOhm were filled with 280-290 mOsm intracellular solution (120 mM potassium-gluconate, 10 mM EGTA, 2 mM MgCl_2_ and 10 mM HEPES pH 7.2). Light was delivered with the pE-4000 (CoolLED) connected to the fluorescence port of a BX51WI microscope (Evident). Photocurrents were measured in voltage clamp mode with 1-s illumination of 9 mW / mm^2^. Wavelengths of illumination light are shown in the figure legend. The obtained traces were baseline-corrected using the trace before light illumination by Igor Pro. Channel closing rates were measured by fitting the decay of photocurrent after 1 s light pulses to monoexponential curves. For the functional analysis, statistical analyses were performed using the GraphPad Prism 10 (Ver 10.1.0) software (GraphPad), and the methods are described in the legends of the figures.

For the measurement of ion selectivity of *Sm*ChR1 shown in Figs. S1B and S1C, all experiments were carried out at room temperature (23 ± 2 °C). Photocurrents were recorded as previously described using an Axopatch 200B amplifier (Molecular Devices, Sunnyvale, CA, USA) under a whole-cell patch clamp configuration^67,68^. The data were filtered at 5 kHz and sampled at 20 kHz (Digidata1550, Molecular Devices, Sunnyvale, CA, USA) and stored in a computer (pClamp10.6, Molecular Devices). The pipette resistance was between 3–10 MΩ. The internal pipette solution for whole-cell voltage-clamp recording contained (in mM) 110 N-methyl D-glucamine, 2 MgCl_2_, 1 CaCl_2_, 10 HEPES, 10 EGTA, 3 glucose, adjusted to pH 7.4 by HCl. The extracellular solution for whole-cell voltage-clamp recording contained (in mM) 140 NaCl, 2 MgCl_2_, 2 CaCl_2_, 10 HEPES, 11 glucose, adjusted to pH 7.4, 140 N-methyl D-glucamine, 2 MgCl_2_, 2 CaCl_2_, 10 HEPES, 11 glucose, adjusted to pH 7.4 or 140 N-methyl D-glucamine, 2 MgCl_2_, 2 CaCl_2_, 10 MES, 11 glucose, adjusted to pH 6.0. The liquid junction potential was calculated and compensated by the pClamp 10.6 software.

For whole-cell patch clamp, irradiation at 530 nm (25 mW/mm^2^) was carried out using WheeLED (parts No. WLS-LED-0530-03, Mightex, Toronto, Canada) controlled by computer software (pCLAMP10.6, Molecular Devices). The light power was directly measured at an objective lens of microscopy by a visible light-sensing thermopile (MIR-100Q, SSC Inc., Mie, Japan).

### Design and functional characterization of the C1 chimeras

The N-terminal domain of C1C2 (residues 1–70) contains the epitope recognized by the anti-C1C2 Fab^38^. This domain was substituted for the corresponding region of six cation channelrhodopsins (CCRs: bReaChES, *Co*ChR, ChroME2s, *Cn*ChR2, *Kn*ChR and *Ts*ChR) and three anion channelrhodopsins (ACRs: *Gt*ACR1, *R2*ACR_142 and *A1*ACR1). The six CCR constructs shared a junction defined by sequence alignment. The junction was optimized separately for each ACR (Figs. S2 and S3A). Expression and stability of the GFP-tagged constructs were assessed by fluorescence-detection size-exclusion chromatography (FSEC) (Prominence and Nexera systems, Shimadzu)^69^. Photocurrents were recorded by automated whole-cell patch clamp (SyncroPatch 384, Nanion Technologies GmbH). For each chimera, the photocurrent amplitude and the time constant of current decay after light offset were normalized to the corresponding values for the parental construct (Fig. S3B).

### Expression and purification of the C1 chimeras

All nine C1 chimeras carried a protease-cleavable monomeric enhanced GFP (mEGFP)–polyhistidine tag at C-terminus. The bReaChES, *Kn*ChR, and *Ts*ChR chimeras additionally contained a trafficking sequence (KSRITSEGEYIPLDQIDINV) between the ChR and the protease cleavage site. The constructs were expressed in *Spodoptera frugiperda* (Sf9) cells using the pFastBac baculovirus system. Suspension cultures were infected at 3.5 × 10^6^ cells/mL and incubated at 27.5 °C. All-*trans* retinal (ATR) (Sigma) was added in 10 µM at the final concentration after 24 h, and cells were harvested approximately 24 h later by centrifugation at 5,000–6,000 × g for 12 min (Avanti J26-S XP and JLA8.1000 rotor, Beckman Coulter).

Cell pellets were resuspended in low-salt buffer (20 mM HEPES–NaOH, pH 7.5, 20 mM NaCl, 10 mM MgCl_2_, 1 mM benzamidine, 1 µg/mL leupeptin, TurboNuclease (Accelagen), and 10 µM ATR) and centrifuged at 10,000 × g for 30 min. After a second wash, the pellets were homogenized with a glass Dounce homogenizer in high-salt buffer (20 mM HEPES–NaOH, pH 7.5, 1 M NaCl, 10 mM MgCl_2_, 1 mM benzamidine, 1 µg/mL leupeptin, TurboNuclease, and 10 µM ATR) and centrifuged at 125,000 × g for 1 h using a large-scale ultracentrifuge system (Optima XE and Type 45 Ti rotor, Beckman Coulter). The high-salt wash was repeated twice.

Membranes were solubilized for 2 h at 4 °C in a buffer containing 20 mM HEPES–NaOH, pH 7.5, 500 mM NaCl, 20% glycerol, 5 mM imidazole, 1 mM benzamidine, 1 µg/mL leupeptin, TurboNuclease, 1% n-dodecyl-β-D-maltoside (DDM) (Glycon), and 0.2% cholesteryl hemisuccinate (CHS) (Sigma) (DDM:CHS = 5:1). The extract was centrifuged at 125,000 × g for 1 h, and the supernatant was incubated with Ni-NTA Superflow resin (Qiagen) for 1 h at 4 °C. Detergent was exchanged on the column step-wisely with 2.5 column volumes (CV) of DC/GC wash buffer 1 (20 mM HEPES–NaOH, pH 7.5, 100 mM NaCl, 50 mM imidazole, 0.05% DDM, and 0.01% CHS), then 2.5 CV of DC/GC wash buffer 2 (20 mM HEPES–NaOH, pH 7.5, 100 mM NaCl, 50 mM imidazole, 0.05% DDM, 0.016% CHS, 0.06% glyco-diosgenin (GDN) (Anatrace)), and finally 2.5 CV of DC/GC wash buffer 3 (20 mM HEPES–NaOH, pH 7.5, 100 mM NaCl, 50 mM imidazole, 0.06% GDN, and 0.006% CHS (GDN:CHS = 10:1)). Target protein was eluted with 300 mM imidazole. The affinity tag was removed with in-house His-tagged human rhinovirus 3C (HRV3C) protease (homemade), and the sample was reapplied to Ni-NTA resin. The flow-through was concentrated and purified by size-exclusion chromatography (SEC) (ÄKTA pure 25 L, Cytiva) in GDN/CHS SEC buffer (20 mM HEPES–NaOH, pH 7.5, 100 mM NaCl, 0.03% GDN and 0.003% CHS). Peak fractions were pooled, concentrated by using Amicon ultra-4 MWCO 50 k (Merck Millipore), flash-freezed in liquid nitrogen, and stored at −80 °C.

### Preparation of the ChR–Fab complexes

Each purified chimera was incubated overnight at 4 °C with a fourfold molar excess of the previously described anti-C1C2 Fab (YN6327-08)^38^. The complexes were purified on a Superdex 200 Increase 10/300 GL column (Cytiva) equilibrated in the GDN/CHS SEC buffer. Peak fractions were collected and concentrated to 10–15 mg/mL for cryo-EM.

### Expression and purification of *Sm*ChR1

*Sm*ChR1 (292–600) from *Symbiodinium microadriaticum* was expressed in Sf9 cells without the C1 N-terminal graft and was followed by a trafficking sequence, an HRV3C cleavage site (LEVLFQGP), mEGFP, a Twin-Strep-tag and a His_8_ tag. Cells were washed twice in a buffer containing 20 mM HEPES–NaOH, and pH 7.5, 100 mM NaCl. Cells were directly solubilized with stirring in the dark at 4 °C in a buffer containing 50 mM HEPES–NaOH, pH 7.5, 500 mM NaCl, 20% glycerol, 250 µM TCEP, 1 mM benzamidine, 5 µg/mL leupeptin, TurboNuclease (Accelagen), 1% DDM, and 0.2% CHS.

The extract was ultracentrifuged for 1 h at 4 °C. The supernatant was applied to GFP-nanobody resin (homemade). Detergent was step-wisely exchanged on the column firstly with 10 CV of DC/LC wash buffer 1 (150 mM NaCl, 100 mM HEPES-NaOH pH 7.5, 10% glycerol, 250 µM TCEP, 0.05% DDM, and 0.01% CHS), secondary 10 CV of DC/LC wash buffer 2 (150 mM NaCl, 100 mM HEPES-NaOH pH7.5, 10% glycerol, 250 µM TCEP, 0.05% DDM, 0.1% lauryl maltose neopentyl glycol (LMNG) (Anatrace), and 0.02% CHS), thirdly 10 CV of DC/LC wash buffer 3 (150 mM NaCl, 100 mM HEPES-NaOH pH 7.5, 10% glycerol, 250 µM TCEP, 0.05% DDM, 0.1% LMNG, and 0.01% CHS), and finally with 10 CV of DC/LC wash buffer 4 (150 mM NaCl, 100 mM HEPES-NaOH pH 7.5, 10% glycerol, 250 µM TCEP, 0.05% DDM, 0.05% LMNG, and 0.005% CHS). HRV3C protease was added to the resin, and the suspension was rotated overnight at 4 °C in the dark. The flow-through was concentrated, and ultracentrifuged at 98,600 ×g for 30 min at 4 °C in a TLA-55 rotor. *Sm*ChR1 was further purified by SEC at 4 °C on a Superose 6 Increase 10/300 GL column (Cytiva) in LMNG/CHS SEC buffer (20 mM HEPES–NaOH, pH 7.5, 100 mM NaCl, 250 µM TCEP, 0.005% LMNG, and 0.0005% CHS). Peak fractions were pooled, concentrated by using Amicon ultra-4 MWCO 100 k (Merck Millipore), and immediately proceeded to grid preparation without freezing.

### Cryo-EM grid preparation

Prior to grid preparation, the sample was centrifuged at 98,600 ×g for 30 min at 4 °C using a small-scale ultracentrifuge system (Optima MAX-TL and TLA-55 rotor, Beckman Coulter). The grids were plasma-treated on both sides using a PIB-10 plasma ion bombarder (Vacuum Device) at a current of approximately 10 mA for 1 min per side. 3 µL of protein solution was applied to a freshly glow-discharged R1.2/1.3 Au 300-mesh holey carbon grid (Quantifoil). Samples were vitrified by plunging into liquid ethane cooled by liquid nitrogen with an FEI Vitrobot Mark IV (Thermo Fisher Scientific) at 4 °C with 100% humidity. The blotting force was set as 10. The waiting and blotting times were 10 s and 4 s, respectively. All grid preparations were performed in a dark room under dim red light.

### Cryo-EM data acquisition and image processing

Cryo-EM data of all the ChR–Fab complexes and *Sm*ChR1 were acquired on either a Krios G3i or G4 microscope (Thermo Fisher Scientific) operated at an accelerated voltage of 300 kV and equipped with a BioQuantum energy filter and a K3 direct electron detector (Gatan). Data were collected in electron-counting mode with correlated double sampling (CDS), using a nine-hole image-shift acquisition scheme in EPU. The physical pixel size was 0.83 Å, the total electron exposure ranged from 48.0 to 56.5 e⁻/Å^2^, and the nominal defocus range was −0.8 to −1.6 µm. A total of 6,894 micrographs were collected for bReaChES, 3,861 for *Co*ChR, 8,496 for ChroME2s, 6,657 for *Cn*ChR2, 15,225 for *Kn*ChR and 4,950 for *Ts*ChR, 2,755 for *Gt*ACR1, 14,277 for *R2*ACR_142, 15,587 for *A1*ACR1, and 12,362 for *Sm*ChR1. For the C1C2–Fab complex, we used the previously reported cryo-EM dataset comprising 25,908 micrographs collected in standard electron-counting mode with total electron exposures of 47.0 and 51.7 e⁻/Å^2^ ^38^. Data processing was performed in cryoSPARC v4.6.2-5.0.6^70^. All collected movies were subjected to patch motion correction and patch CTF estimation. Particles were picked using the Template Picker and Topaz^71^ and subjected to multiple rounds of 2D classification, followed by iterative rounds of ab initio reconstruction and heterogeneous refinement. After removal of duplicate particles, subsequent heterogeneous refinement, non-uniform (NU) refinement and, where applicable, local refinement yielded final reconstructions with C2 symmetry at 2.27 Å from 915,724 particles for bReaChES, 2.41 Å from 406,124 particles for *Co*ChR, 2.69 Å from 374,980 particles for ChroME2s, 3.00 Å from 236,313 particles for *Cn*ChR2, 3.03 Å from 56,023 particles for *Kn*ChR, 2.84 Å from 111,998 particles for *Ts*ChR, 2.49 Å from 203,759 particles for *Gt*ACR1, 2.73 Å from 241,718 particles for *R2*ACR_142, 2.76 Å from 293,343 particles for *A1*ACR1, and 2.81 Å from 175,542 particles for *Sm*ChR1. For C1C2, the reconstruction of the entire C1C2–Fab complex without imposed symmetry (C1), obtained from the previously reported dataset,^38^ had an overall resolution of 2.55 Å and comprised 551,758 particles. All reported resolutions were determined using the Fourier shell correlation (FSC) threshold of 0.143. Cryo-EM data collection, reconstruction, refinement, and validation statistics are summarized in Table S1.

### Model building and refinement

Initial models of the C1 chimeras and *Sm*ChR1 were predicted using a local installation of AlphaFold2^72^, except for the *Gt*ACR1 chimera, for which the previously reported crystal structure (PDB 6CSM) was used^30^. The ChR models were fitted to the corresponding cryo-EM maps and adjusted manually in Coot^73^. Atomic models were refined against the maps using Servalcat^74^. Lipid-like densities adjacent to the membrane-facing protein surface were examined in the sharpened and unsharpened maps. Lipid models were built using the criteria described for C1C2^38^. Extended phospholipid-like densities were modeled with partial phosphatidylcholine (PSC), and shorter hydrocarbon-chain densities with UND. Sterol-like densities were modeled as cholesterol (CLR) when only the sterol core was resolved, or as cholesteryl hemisuccinate (Y01) when density also supported the hemisuccinate group. Models were trimmed to the resolved density and checked for local fit and contacts after refinement. All retained fragments were included in the spatial comparisons regardless of their provisional chemical assignment. The C1C2 reference comprises 21 modeled lipids on one protomer (L1–L21). Lipid numbers in other structures, including L101–L118 in *Sm*ChR1, are specific to each model. The final atomic models were inspected against their respective maps, and stereochemistry was assessed with MolProbity^75^. Molecular graphics were prepared with UCSF Chimera,^76^ UCSF ChimeraX,^77^ CueMol2 (http://www.cuemol.org/), and CueMol3^78^.

### Structural superposition and comparison

Corresponding residues were identified using the generic numbering system for microbial rhodopsins (MO)^39^. The alignment of the ten ChRs and *Sm*ChR1 is shown in Fig. S2. Each transmembrane helix (TM) is indexed relative to its x.50 position. In the local alignment of the *Sm*ChR1 TM1–ICL1–TM2 junction, additional loop residues were aligned for sequence comparison only (Figs. 3H and S5D). For the comparison of helices and loops (Figs. S4A and S4B), the monomers were superposed on C1C2 by least-squares fitting of the 153 TM Cα positions common to all ten structures. Pairwise Cα root-mean-square deviations (RMSD) were calculated by superposing each pair of monomers using the same 153 positions. Medians and ranges were calculated separately for the 21 CCR pairs and three ACR pairs.

For residue and lipid comparisons (Figs. 2C–2G and S4C–S4E), each dimer was superposed as a rigid body on Fab-bound C1C2 (2.45 Å, C2 local refinement, PDB 45SO, EMD-83506)^38^. The helical spans of the seven CCRs defined 169 MO positions per protomer, including short internal breaks in helicity. The fit used Cα atoms from both protomers at the available positions. All 169 positions were available in each CCR, 162 in *Gt*ACR1 and *R2*ACR_142, and 158 in *A1*ACR1. The same transformation was applied to the protein, lipids and half-maps. The 2.55 Å reconstruction with no imposed symmetry was used to illustrate the asymmetric N-terminal region and Fab (Fig. S3C).

For Fig. 2C, each aligned position with a Cα atom in all members of a group and a corresponding C1C2 residue was evaluated (217 positions in CCRs and 209 in ACRs). Sequence identity was the fraction of within-group pairs with the same amino acid. Structural dispersion was the root-mean-square distance between paired Cα atoms at that position. The association between these quantities was evaluated across positions using Spearman’s rank correlation for each group.

For comparison of the *Sm*ChR1 and C1C2 dimers, the two structures were superposed by least-squares fitting of the TM2–TM7 Cα atoms of one protomer from each dimer (Fig. 3D). Potential hydrogen bonds in *Sm*ChR1 were identified using a donor–acceptor distance cutoff of 3.5 Å (Fig. 3F).

### Comparison of lipid-like densities across maps

The 21 modeled lipid sites per protomer in Fab-bound C1C2 (2.45 Å) served as the reference (L1–L21). The seven C2-symmetric CCR dimers were superposed using C1C2 as the reference and fitting both protomers together by least squares (338 Cα atoms per dimer). The fit included 169 MO-aligned positions per protomer spanning TM1 (1.34–1.57), TM2 (2.45–2.63), TM3 (3.40–3.58), TM4 (4.40–4.58), TM5 (5.42–5.69), TM6 (6.34–6.59) and TM7 (7.35–7.68).

We then used this common reference frame to determine how many of the seven CCRs showed lipid-like density at each position along the membrane-facing surface of the dimer. Both half-maps of each CCR were sampled independently on a common 1 Å grid by trilinear interpolation. Each half-map was normalized as (d − b)/(m − b), where d is the sampled density, b is the whole-map median and m is the median density at backbone atoms (N, Cα, C and O) of all transmembrane residues assigned a microbial opsin (MO) number in both protomers. A Gaussian filter (σ = 0.75 Å) was then applied.

We first defined a common search region around the membrane-facing surface of the C1C2 dimer. Grid points were retained if they were 2.5–8 Å from the nearest C1C2 protein atom, within 23.6 Å of the membrane midplane defined by PPM^79^ (16.6 Å hydrophobic half-thickness plus a 7 Å margin), and within 19.6 Å of the dimer midplane measured along the C1C2 symmetry axis. All retained points were at least 4 Å inside the boundaries of every half-map. Within this region, each CCR contributed one count at a grid point if the density in both normalized, smoothed half-maps was ≥0.20 and the nearest protein and retinal carbon atoms in that CCR were 2–8 Å and ≥2 Å away, respectively. This gave a count from zero to seven at each grid point.

To visualize where density was shared at the 21 reference lipid sites, we mapped these counts onto the C1C2 lipid-density surface as shown in Fig. 2D. The unsharpened C1C2 full map was contoured at 2.5 standard deviations above its mean. Surface triangles were assigned to the nearest modeled lipid if their centroids were within 3 Å of that lipid and closer to it than to the protein. Grid points within 3 Å of a modeled lipid were likewise assigned to the nearest lipid copy. After two rounds of subdivision, each triangle was colored by the highest count among grid points within 2 Å of its centroid that were assigned to the same lipid copy. To identify sites with an extended area of shared density, we summed the areas of triangles supported by six or seven CCRs for each lipid copy and averaged the two symmetry-related copies. Five sites met the labeling criterion of a mean area ≥100 Å^2^ (L1, L2, L3, L11 and L14).

### Comparison of lipid-binding pockets across seven CCRs

For each of the 21 C1C2 lipid sites, we compared the percentage of lipid atoms near density in other CCRs with the amino acid identity at lipid-contact positions (Fig. 2E).

For the x-axis, we considered one copy of each modeled C1C2 lipid. We selected grid points within 3 Å of its atoms at which both normalized half-maps reached the 0.20 threshold in at least four of the six other CCRs. Neighboring grid points were grouped into contiguous regions using 26-neighbor connectivity. For each region, we calculated the percentage of C1C2 lipid atoms within 2 Å of its grid points. We plotted the highest percentage obtained for a single region at each site. Sites with no qualifying region were assigned a value of zero.

For the y-axis, we first identified the lipid-contacting residues at the corresponding site in each CCR. To assign a modeled lipid fragment to a C1C2 site, we considered both symmetry-related copies of every fragment, regardless of chemical assignment. We selected the fragment with an atom within 3 Å of the greatest number of reference lipid atoms and retained the assignment if at least 50% of the reference atoms met this criterion. Ties were resolved by the fraction of fragment atoms within 3 Å of a reference atom (higher first), then by the mean distance from each reference atom to its nearest fragment atom (shorter first), and finally by input order. Sites were assigned independently. For each assigned fragment, we recorded the MO number and protomer of every transmembrane residue with a side-chain atom within 4.5 Å of a lipid atom.

For each pair of CCRs with a fragment assigned to the same site, we compared the amino acids at positions where the corresponding side chains contacted the lipid in both structures. Pairwise amino acid identity was the percentage of these shared positions occupied by the same amino acid. The value plotted for each site was the unweighted mean across pairs with at least one shared contact position. Circle area indicates the number of contributing pairs.

Each C1C2 lipid site was assigned to the extracellular or intracellular leaflet based on the median depth of its atoms. The median value on each axis was calculated separately for the eight extracellular and thirteen intracellular sites. Four sites (L1, L2, L3 and L11) scored at or above both medians for their leaflet and met the surface area criterion in Fig. 2D. We examined the lipid-contacting residues at these four sites in Fig. S4D and the dimer-interface motifs at L1–L3 in Fig. 2F.

### Conserved lipid-contacting residues

To identify the helices bordering each of the 21 C1C2 lipid sites, we recorded every transmembrane helix with a atom within 4.5 Å of an atom of the modeled lipid. Sites were grouped by their neighboring helices, with L1–L3 classified separately as dimer-interface sites (Fig. S4C).

At the four sites selected above (L1, L2, L3 and L11), we examined which lipid-contacting residues were conserved across the seven CCRs (Fig. S4D). We first identified C1C2 side chains within 4.5 Å of the lipid, using the shortest distance between side-chain of protein residues and lipid atoms. For each residue, we then counted how many CCRs had the same amino acid at the corresponding MO position and how many had a side chain at that position within 6.0 Å of the assigned lipid. These counts were evaluated independently. A residue was included in Fig. S4D if the amino acid was identical to that in C1C2 in at least five of the seven CCRs and the lipid contact was present in at least six.

To identify the dimer-interface motifs shown in Fig. 2F, we applied stricter criteria at L1–L3. A residue had to be identical in all seven CCRs, and its side chain had to lie within 6.0 Å of the lipid in every CCR with a fragment assigned to that site (seven CCRs at L1 and L2, six at L3). These criteria identified the KWTF motif at L1. At the adjacent L2 and L3 sites, contacts were evaluated separately for each lipid. W^2.45^ and Y^2.49^ met the criteria at both sites, and Y′^5.53^ met them at L2, together defining the WYY motif across the two sites.

### Lipid contacts near retinal

To identify modeled lipids close to retinal, we compared all 243 lipid fragments in the seven CCR and three ACR dimers (Fig. S4E). For each fragment, we measured the shortest distance between any lipid atom and any of the 20 retinal carbon atoms in either protomer. Symmetry-related lipid copies were counted once, and the Schiff-base lysine was excluded from the retinal atom set. Three structures had a modeled lipid within 4.5 Å of retinal (*Co*ChR, *Ts*ChR and *A1*ACR1).

For each of these three structures, we selected the closest lipid–retinal pair and identified the side chains that approached both molecules (Fig. 2G). A side chain from either protomer was included if its minimum atom distance was ≤4.5 Å to retinal and ≤6.0 Å to the lipid. The two distances were measured independently and could involve different atoms of the same side chain. Residue labels follow the parental sequence numbering and MO alignment in Fig. S2.

### Analysis of predicted Alveolata ChR oligomers

One retinal-containing AlphaFold 3 dimer model per sequence was analyzed for 37 Alveolata ChRs^80^. To determine whether TM1 was exchanged between protomers, each chain was fitted to the experimental *Sm*ChR1 TM2–TM7 core using the Cα atoms corresponding to residues 346–370, 391–412, 420–440, 445–466, 484–505 and 516–554. After this fit, TM1 from each predicted chain (positions corresponding to *Sm*ChR1 315–331) was compared with TM1 in the experimental bundle. The chain with the lower TM1 Cα RMSD was assigned as the donor. Assignments were checked for both chains and repeated with TM1 windows of 311–335 and 317–329. Three candidate trimers (*Cv*ChR6a, *Cv*ChR7, and *Cv*ChR8a) were excluded from the local dimer analysis.For comparison of the ICL1–TM2 junction (Fig. 3I), the backbone ψ angles of Pro345 in the experimental *Sm*ChR1 structure and Glu48 in the AF3 model of *Ae*ChR2a were calculated from the N(i)–Cα(i)–C(i)–N(i+1) dihedral.

ICL1 length was defined as the number of residues between the last helical residue of TM1 and the first helical residue of TM2 (Fig. S5D). Helix boundaries were determined from consecutive backbone i→i+4 hydrogen bonds using a Kabsch–Sander energy cutoff of −0.5 kcal/mol. Experimental structures were used for *Sm*ChR1 and the ten reference ChRs, and AF3 models were used for the remaining 36 Alveolata ChRs.

### AlphaFold 3 analysis of TM1 placement in reciprocal ICL1–TM2 chimeras

To assess how the ICL1–TM2 junction influences TM1 placement, we modeled two reciprocal chimeras as homodimers using AlphaFold 3. In *Vb*ChR2, residues 49–57 were replaced with *Ae*ChR2a residues 44–52. In *Ae*ChR2a, residues 41–52 were replaced with *Vb*ChR2 residues 44–57. We examined all five models generated for each chimera. After aligning the TM2–TM7 core of each chain, we assessed the position of TM1 and identified the helices it contacted in either chain. Two helices were considered to be in contact if any pair of atoms was within 5 Å. An intrachain arrangement was assigned when TM1 packed against TM2 and TM7 of its own chain. Reciprocal swapping required TM1 from each chain to occupy the partner bundle and contact its TM2 and TM7. Models in which TM1 extended away from its own bundle and contacted the partner’s TM4 and TM5 were recorded separately. Figure 3J shows the highest-ranked model exhibiting the indicated arrangement for each chimera.

### UV–visible spectroscopy of *Ts*ChR, *Kn*ChR, or *A1*ACR1 mutants

Cells expressing *Ts*ChR, *Kn*ChR, *A1*ACR1, and their mutants were suspended in solubilization buffer containing 20 mM HEPES–NaOH (pH 7.5), 500 mM NaCl, 20% glycerol, and 1% DDM/CHS (5:1). Samples were solubilized for 60–120 min at 4 °C in the dark and centrifuged at 98,600 ×g for 30 min at 4 °C. The solubilized proteins were incubated with GFP nanobody resin for 2 h at 4 °C. The resin was washed with a buffer containing 20 mM HEPES–NaOH (pH 7.5), 100 mM NaCl, 0.05% DDM, and 0.01% CHS. Target proteins were eluted from the resin after overnight HRV 3C protease cleavage reaction in the dark under dim red light. The collected fractions were ultracentrifuged at 98,600 ×g for 30 min at 4 °C and subjected to UV–visible absorption spectroscopy (Figs. 4C, 4E, 4F, and S6).

### Phylogenetic analysis

Amino acid sequences of 311 channelrhodopsins were aligned using MAFFT v7.453^81^. A maximum-likelihood phylogenetic tree was inferred with IQ-TREE v3.1.3 using the LG+F+I+G4 model and 1,000 ultrafast bootstrap replicates^82,83^ and visualized with iTOL v6^84^.

### Structure-based sequence alignment and MO numbering

A structure-based sequence alignment of 11 channelrhodopsins was generated using US-align,^85^with C1C2 used as the reference for combining the pairwise alignments (Fig. S2). The resulting alignment was manually curated to maintain consistency with the microbial opsin (MO) numbering system^39^. Because *Sm*ChR1 forms a TM1-swapped dimer, a seven-transmembrane-helix structural unit was constructed from TM2–TM7 of one protomer and TM1 of the other protomer. The transmembrane regions of this structural unit were compared with structures in the MO numbering dataset using US-align. Among the 69 experimentally determined structures examined, chain A of the *Haloquadratum walsbyi* middle rhodopsin structure (PDB ID: 8WEW)^86^ showed the lowest Cα root-mean-square deviation (RMSD; 1.43 Å over 155 aligned residues). *Sm*ChR1 F323 was assigned as MO position 1.50, and MO numbers were assigned to the TM1 region. *Sm*ChR1 TM1 was then aligned with the other sequences according to these positions.

### Pore analysis

The pore structures of 11 channelrhodopsins were analyzed using HOLLOW 1.3. A common membrane slab was defined from the mean membrane position and thickness estimated by TmDet 4.1.9^87^. The resulting slab was applied to all 11 structures.

HOLLOW calculations were performed on the full oligomeric structures using a grid spacing of 1.0 Å, an interior probe radius of 1.4 Å, and a surface probe radius of 8.0 Å^88^. Points within or near the membrane and the protomer of interest were retained, and pore-associated points were manually selected.

## Data Availability

The cryo-EM density map and atomic coordinates for C1C2, bReaChES, *Co*ChR, ChroME2s, *Cn*ChR2, *Kn*ChR, *Ts*ChR, *Gt*ACR1, *R2*ACR_142, *A1*ACR1, and *Sm*ChR1 have been deposited in the Electron Microscopy DataBank and PDB, under accessions EMD-84889, EMD-82643, EMD-82644, EMD-82645, EMD-82646, EMD-82647, EMD-82648, EMD-85807, EMD-82649, EMD-82650, and EMD-85808, and 47VY, 44JM, 44JN, 44JO, 44JP, 44JQ, 44JR, 49CY, 44JS, 44JT, 49CZ, respectively. All other data are available upon request to the corresponding authors.

## Acknowledgements

We thank to K. Hasegawa and A. Ohira (UTokyo) for administrative support. We also thank Hana Obata, Mai Kugawa, and Koya Saji for their assistance with protein purification; Hiromu Yawo for his advice on electrophysiological experiments; Masaki Tsujimura for his assistance with structure-based simulations; and Aoi Matsushita for her assistance with cell handling. We also acknowledge ChatGPT, a multimodal large language model created by OpenAI to improve the readability of this manuscript. Note that, after using this tool, we reviewed and edited the content as needed and took full responsibility for the content of the publication.

This work was supported by the Takeda Science Foundation (to H.E.K. and N.N.), the Nakajima Foundation (to M.F.), the Japan Agency for Medical Research and Development (AMED) (25bm1123072h0001 to S.P.T., JP25ama121007 to S.I. and N.N., and JP24bm1123057/JP26ak0101309 to H.E.K.), Japan Society for the Promotion of Science (JSPS) KAKENHI (JP24KJ0788 to S.T., JP25K09525/JP24H02262 to M.F., JP26H00466/JP26K18265 to S. K., 26K09512 to S.H., 26H00459 to S.P.T., 21H04969/26H02365 to H.K., and JP22K19265/JP22H00400/JP25H01338 to H.E.K.), JST Act-X (JPMJAX222F to M.F.), JST PRESTO (JPMJPR24OF to M.F., JPMJPR25G to S.H.), JST FOREST (JPMJFR204S to H.E.K.), JST CREST (JPMJCR25B5 to S.P.T. and JPMJCR21P3/JPMJCR23B1 to H.E.K.). This work was partially supported by the Joint Usage/Research Center Program of the Institute for Life and Medical Sciences at Kyoto University (N.N.). This research was supported by Research Support Project for Life Science and Drug Discovery (Basis for Supporting Innovative Drug Discovery and Life Science Research (BINDS)) from AMED under Grant Number JP24ama121002 and JP25ama121002.

## Author Contributions

M.F., K.E.K., M.W., and Y.T. produced the proteins and prepared cryo-EM grids. M.F. and T. Kusakizako obtained cryo-EM images, using the platform developed by O.N. S.T., K.E.K., M.W., T. Kusakizako, and T.E.M. processed cryo-EM data. M.F., K.E.K., and S.T. built the model and refined the structure. S.K. performed HEK293 manual patch clamp with the support of A.F. and K.K. S.H. performed ND7/23 manual patch clamp with the support of S.P.T. and H.K.. H.I. and A.O. conducted cloning and mutagenesis. S.T., T. Kuno measured UV-vis absorption spectra and S.T. designed mutants. Y.O. performed structural prediction. T.U. and K.L. produced the anti-C1C2 Fab using the platform developed by S.I. and N.N. S.K. performed automated patch clamp with T.M. and T.O. Y.N. and S.Y. mined in-house metagenome and transcriptome databases. Y.S.K. and K.D. provided valuable input on structural and electrophysiological considerations. S.T., M.F., S.K., and H.E.K. wrote the manuscript with input from all authors. H.E.K. supervised all aspects of the research.

## Competing Interests

K.D. is a co-founder and Scientific Advisory Board member of Stellaromics and Maplight Therapeutics, and a Scientific Advisory Board member of BrightMinds Biosciences.

**Figure S1.**
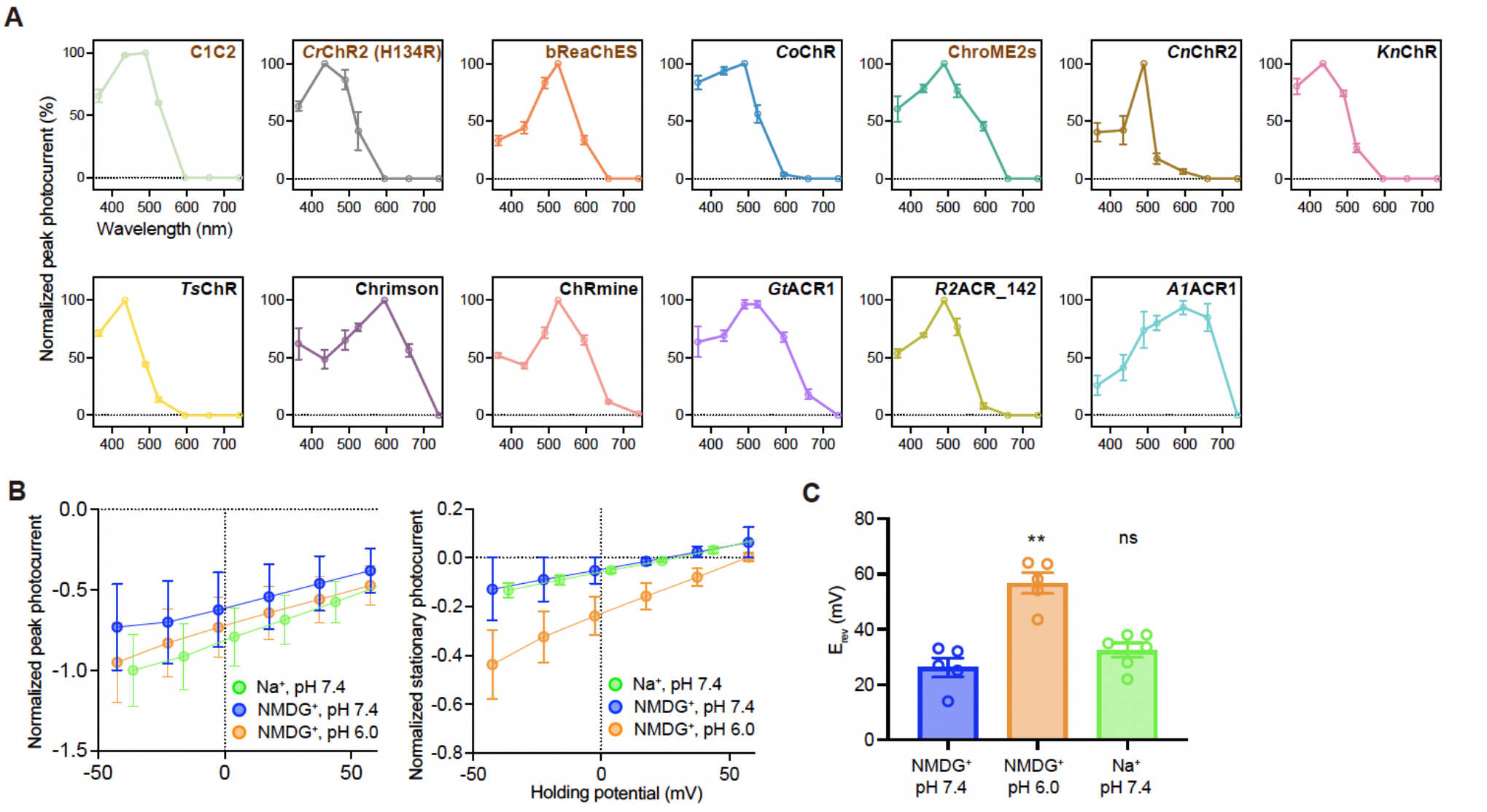
Action spectra of the benchmark panel and ionic dependence of *Sm*ChR1 photocurrents. **(A)** Normalized peak photocurrents at the indicated wavelengths for the 13 ChRs plotted. For each channel the largest measured response is set to 100%. Points and error bars show mean ± SEM (n = 3). **(B)** Peak (left) and stationary (right) *Sm*ChR1 current–voltage relationships in ND7/23 cells under 530-nm illumination. The external solution contained Na⁺ at pH 7.4 (green), N-methyl-D-glucamine (NMDG^+^) at pH 7.4 (blue), or NMDG^+^ at pH 6.0 (orange). Currents are shown relative to the Na^+^, pH 7.4 reference. Values are means ± SEM (n = 5–6). **(C)** Reversal potentials derived from stationary currents under the three conditions in (B). Points represent individual cells and bars show means ± SEM (n = 5–6); one-way ANOVA with Dunnett’s test. **p < 0.01. ns, not significant. Comparisons are with NMDG^+^ at pH 7.4.

**Figure S2.**
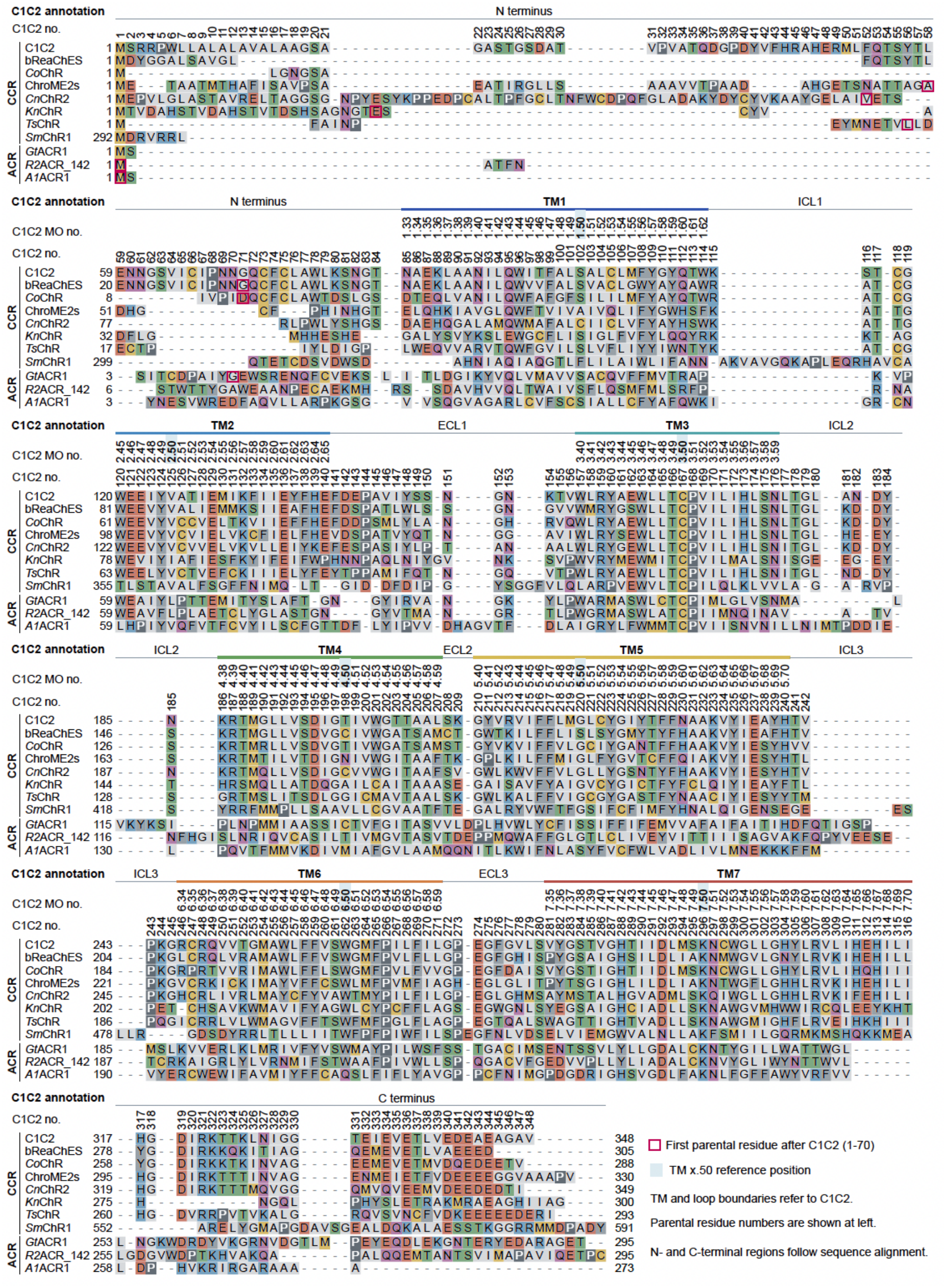
Alignment of parental channelrhodopsin sequences and microbial opsin reference positions. Structure-based alignment of the seven conventional dimeric CCRs, *Sm*ChR1 and three ACRs. Numbers at the left of each row refer to the parental sequence. The headers give C1C2 residue numbers, helix and loop boundaries, and microbial opsin (MO) positions for C1C2 as a reference. Pale blue marks the x.50 reference position of each helix. In each of the nine C1 chimeras, a pink square marks the first parental residue following C1C2 residues 1–70. The N– and C-terminal regions follow the sequence alignment. *Sm*ChR1 numbering refers to the full-length protein.

**Figure S3.**
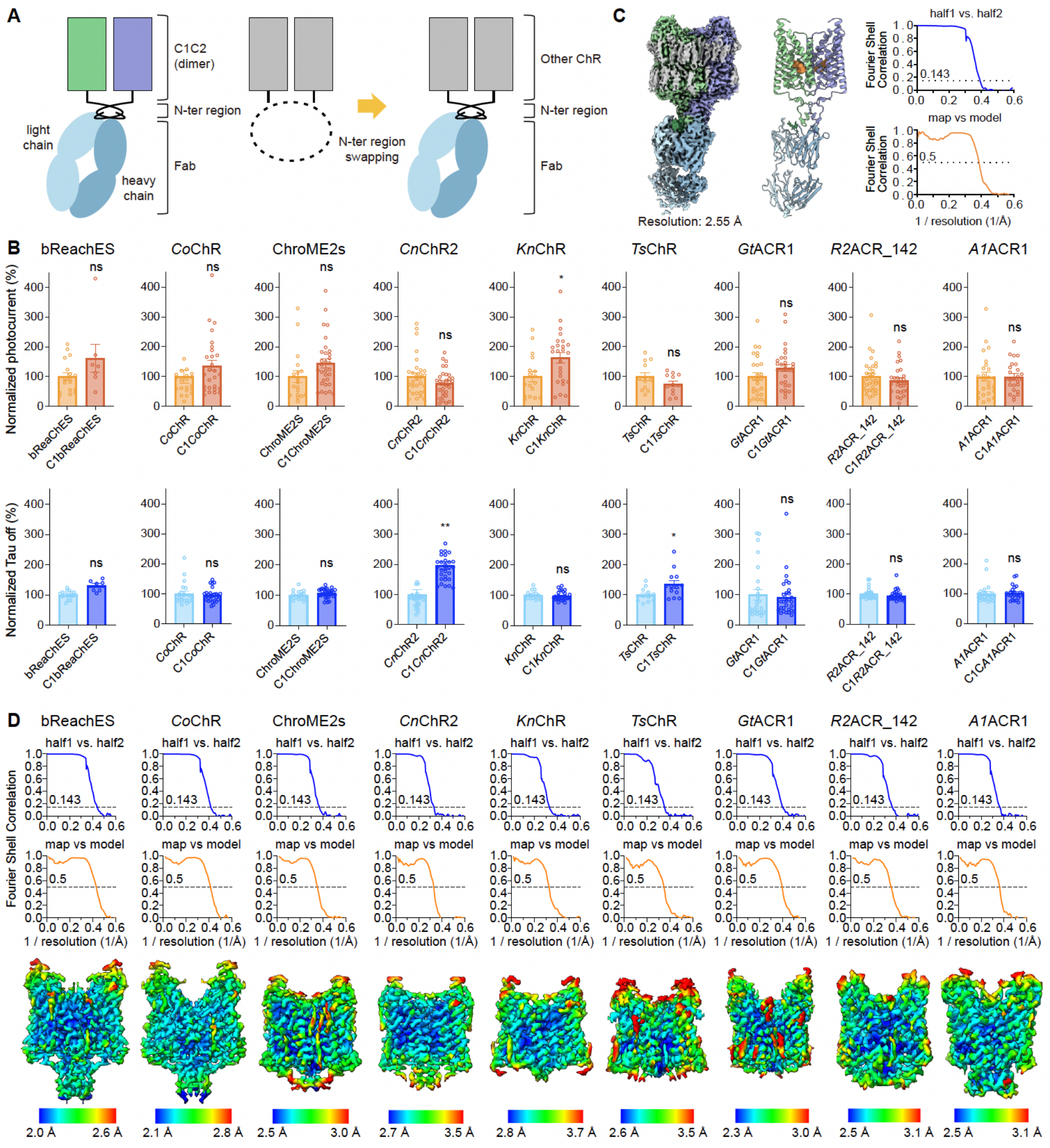
Design, functional comparison and cryo-EM validation of the C1 chimeras. **(A)** Grafting the extracellular N-terminal segment of C1C2 onto a target ChR transfers the epitope recognized by the anti-C1C2 Fab. The light and heavy chains of the Fab are shown in light and dark blue, respectively. **(B)** Whole-cell photocurrent amplitude (top) and the time constant of current decay after light offset (bottom) for the nine parental ChRs and their C1 chimeras, measured by automated patch clamp. Each measure is normalized to the corresponding parental mean (100%). Points represent individual recordings and bars show means ± SEM (n = 9–40); t-test. *p < 0.05 and **p < 0.01. ns, not significant. Comparisons are between a chimera and its parent. The label ns indicates a nonsignificant difference between a chimera and its parent. **(C)** Cryo-EM map and atomic model of the full C1C2–Fab complex reconstructed without imposed symmetry (2.55 Å, PDB 47VY). The Fourier shell correlation (FSC) curves at right compare the two half-maps (blue) and the map with the model (orange). **(D)** Half-map FSC (top), map–model FSC (middle) and local resolution (bottom) for the nine C1 chimeras. Dashed lines mark FSC values of 0.143 and 0.5 for the half-map and map–model comparisons, respectively. The color scale below each map gives local resolution in angstroms.

**Figure S4.**
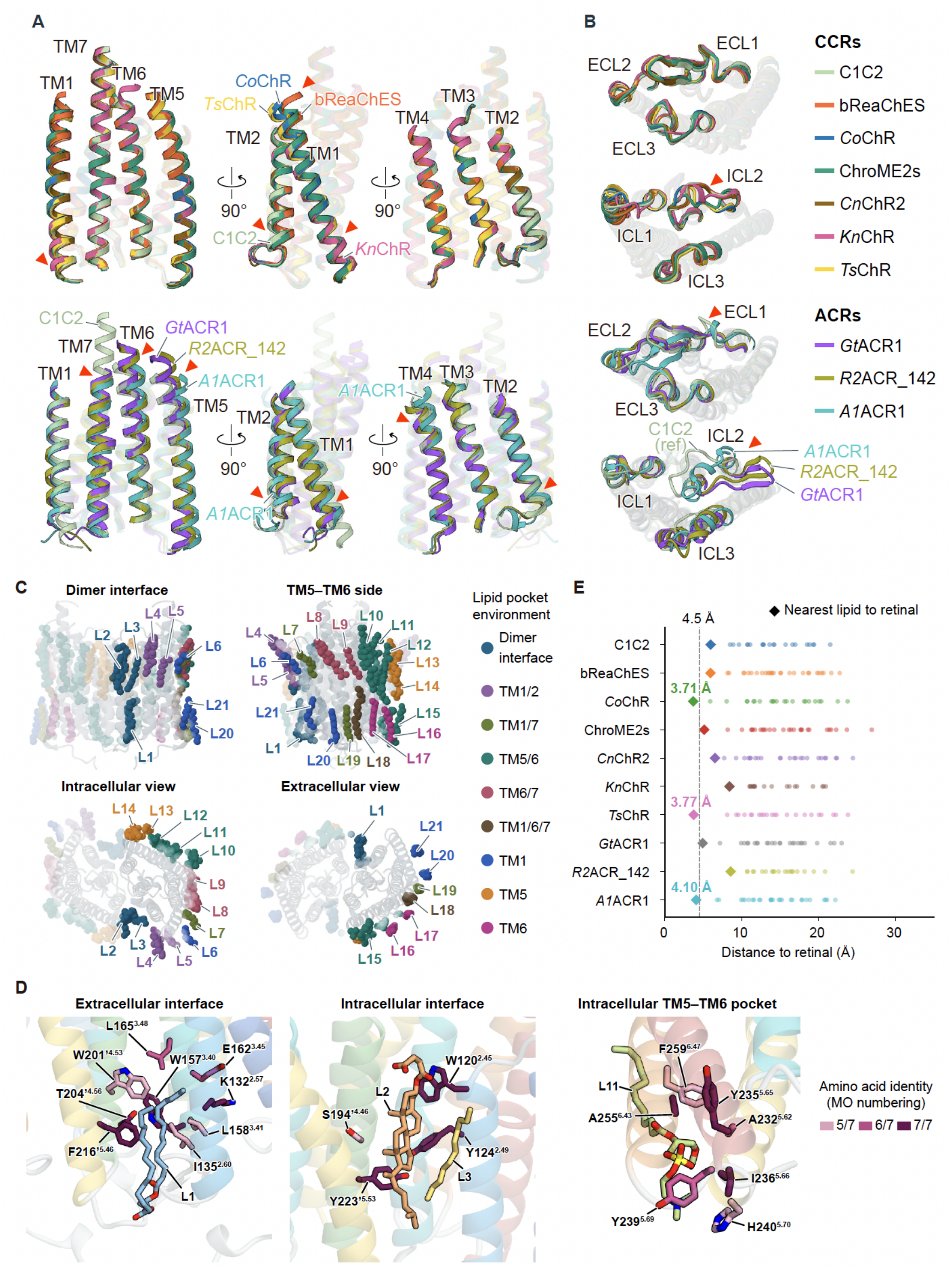
Helix and loop variation in dimeric channelrhodopsins and the positions of modeled lipids. **(A)** Transmembrane helices of seven CCRs (top) and three ACRs (bottom), superposed on C1C2 and shown in three side views at 90° intervals. C1C2 is shown in pale green as a reference in both rows. Red arrowheads mark local differences in helix position. **(B)** Extracellular loops (ECL1–ECL3) and intracellular loops (ICL1–ICL3) from the superpositions in (A). Arrowheads mark differences in ICL2 among CCRs and in ECL1 and ICL2 among ACRs. **(C)** The 21 modeled C1C2 lipids (L1–L21), viewed from the dimer interface, the TM5–TM6 side, intracellular side, and extracellular side. Colors distinguish the dimer-interface sites (L1–L3) and identify the helices bordering the other pockets. **(D)** C1C2 side chains lining the extracellular L1 pocket, the adjacent intracellular L2/L3 pockets, and the intracellular TM5–TM6 pocket at L11. Each side chain shown lies within 4.5 Å of the modeled lipid in C1C2, and the corresponding side chain lies within 6.0 Å of an assigned lipid in at least six of the seven CCRs. Shading indicates how many CCRs have the C1C2 amino acid at that MO position (five, six or seven). Primes denote the partner protomer. **(E)** Shortest atom distances between each modeled lipid fragment and retinal in the ten dimeric ChRs. Each point represents one of 243 lipid fragments, with symmetry-related copies counted once. Diamonds mark the closest lipid in each structure. Only *Co*ChR (3.71 Å), *Ts*ChR (3.77 Å) and *A1*ACR1 (4.10 Å) fall within the 4.5 Å cutoff (dashed line).

**Figure S5.**
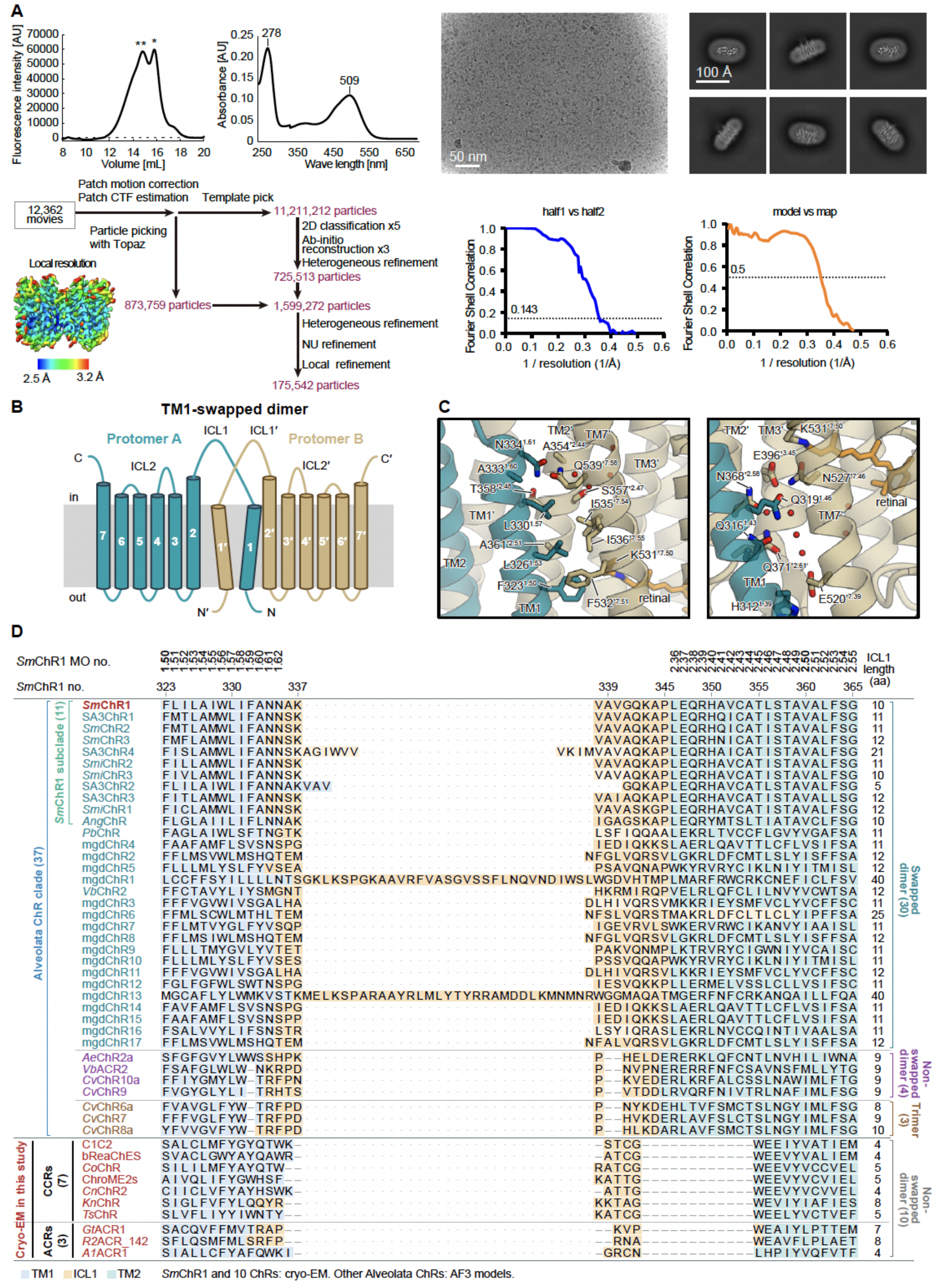
Purification and structure determination of *Sm*ChR1. **(A)** Fluorescence-detection size-exclusion chromatogram (excitation, 280 nm; emission, 350 nm), UV–visible absorption spectrum and representative two-dimensional class averages of *Sm*ChR1 (scale bar, 100 Å). The earlier (**) and later (*) elution peaks presumably correspond to the dimer and monomer, respectively. The absorption maximum in the visible range is 509 nm. The processing workflow combined template-based and Topaz particle picking. The final reconstruction used 175,542 particles and reached 2.81 Å resolution. The map is colored by local resolution. Blue and orange curves show half-map and map–model FSC, with dotted lines at 0.143 and 0.5, respectively. **(B)** Membrane topology of the TM1-swapped *Sm*ChR1 dimer. Each chain contributes TM1 to the seven-helix bundle of its partner. Teal and khaki distinguish the two chains, and primes identify the partner chain. **(C)** Packing of the exchanged TM1 against TM2′ and TM7′ of the partner chain (left) and the polar environment facing the putative ion pathway (right). Red spheres are modeled water molecules. Retinal and its covalently linked Lys531′ are shown in the partner bundle. **(D)** Alignment from the intracellular end of TM1 through ICL1 into TM2 in 37 Alveolata ChRs and ten reference ChRs. The Alveolate sequences are grouped into 30 TM1-swapped dimers (including the experimental *Sm*ChR1 structure), four predicted non-swapped dimers, and three candidate trimers. Of the 37 Alveolate ChRs, only *Sm*ChR1 has an experimental structure. The other assignments are based on AF3 models. Blue, orange and teal shading marks TM1, ICL1 and TM2, respectively. The headers give *Sm*ChR1 residue numbers and helical MO positions. The right-hand column gives ICL1 length in residues.

**Figure S6.**
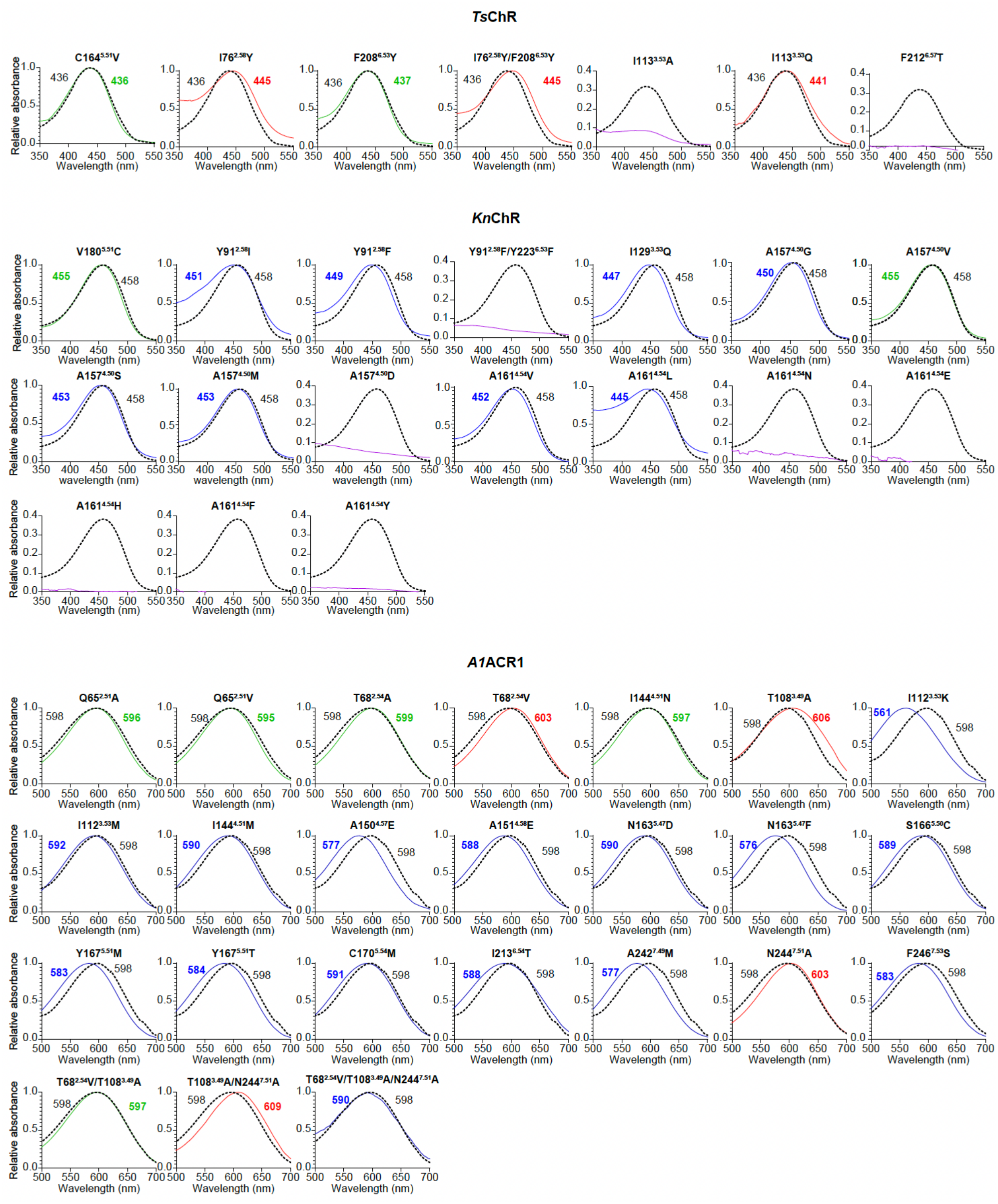
Absorption spectra of purified *Ts*ChR, *Kn*ChR and *A1*ACR1 variants. Spectra are grouped by protein and labeled with the substitution and its MO position. Dotted black curves show the corresponding wild type. Colored curves show variants with red-shifted (red), blue-shifted (blue) or similar (green) absorption maxima. Peak wavelengths are given in nanometers. Purple traces indicate little or no detectable retinal absorption peak. Spectra with a resolved retinal band were normalized to that peak. Spectra without a resolved band were normalized to absorbance at 280 nm.

**Figure S7.**
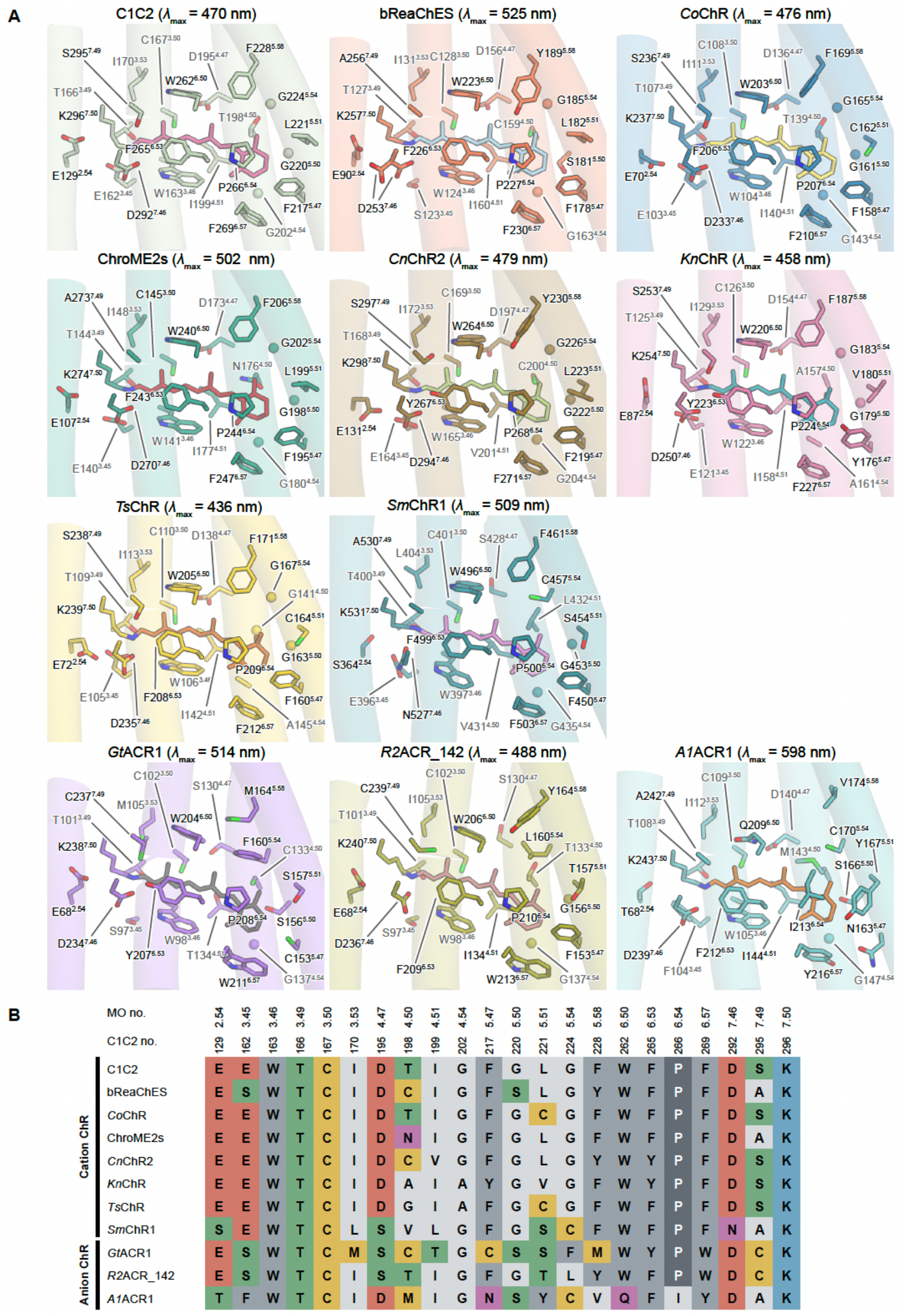
Residues surrounding retinal in 11 channelrhodopsin structures. **(A)** Retinal-binding pockets of the indicated CCRs and ACRs, with retinal and neighboring side chains shown as sticks. Each protein’s absorption maximum is given above its structure. **(B)** Amino acids at 22 aligned retinal-pocket positions. Column headers give MO and C1C2 residue numbers. Each row corresponds to one structure in (A).

**Figure S8.**
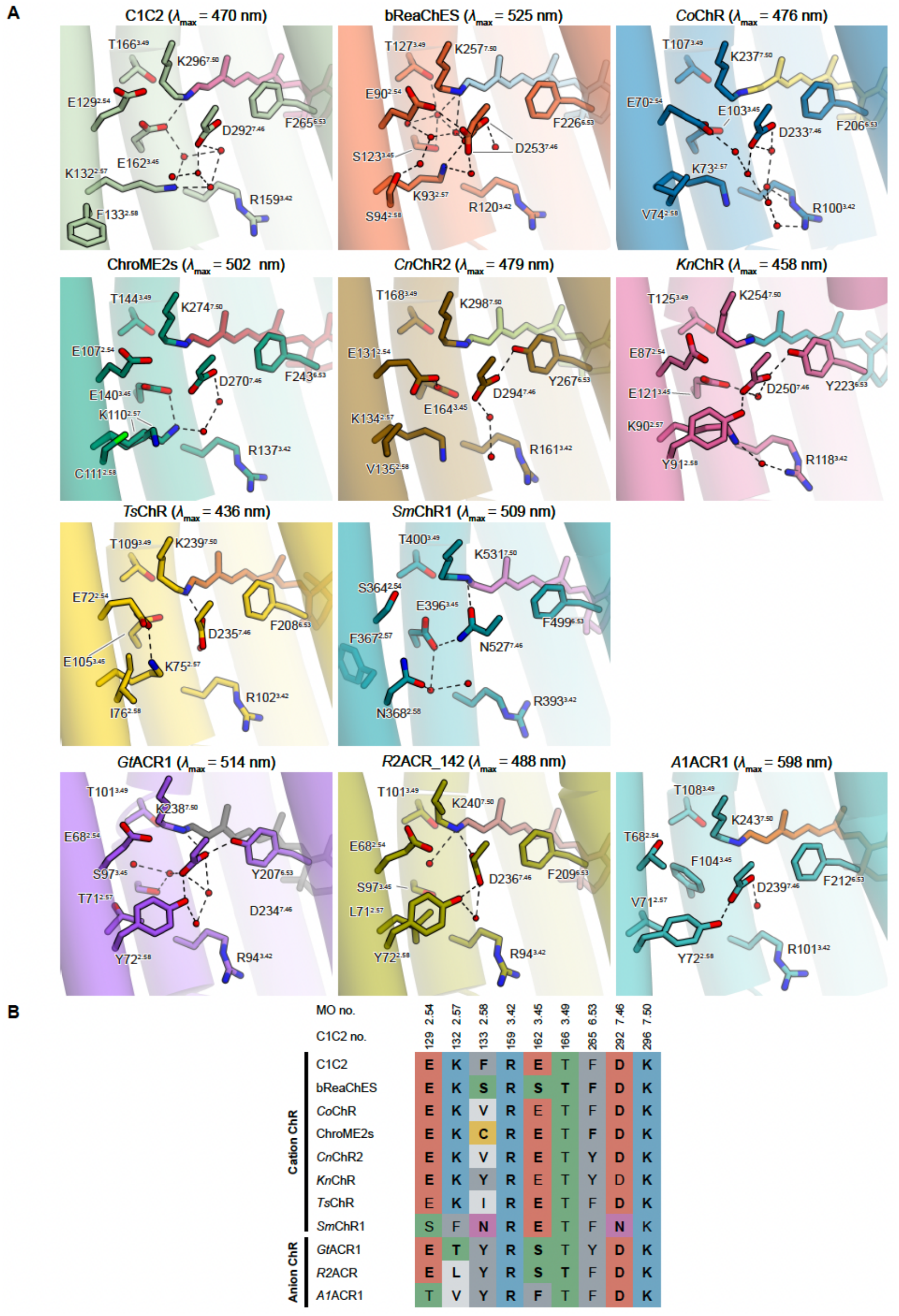
Local environment of the retinal Schiff base in 11 channelrhodopsins. **(A)** Retinal Schiff base, nearby side chains and modeled waters (red spheres) in the indicated CCRs and ACRs. Dashed lines mark candidate polar contacts in the structural models. **(B)** Amino acids at nine aligned positions surrounding the Schiff base. Columns are indexed by MO and C1C2 residue numbers and rows identify the channels.

**Figure S9.**
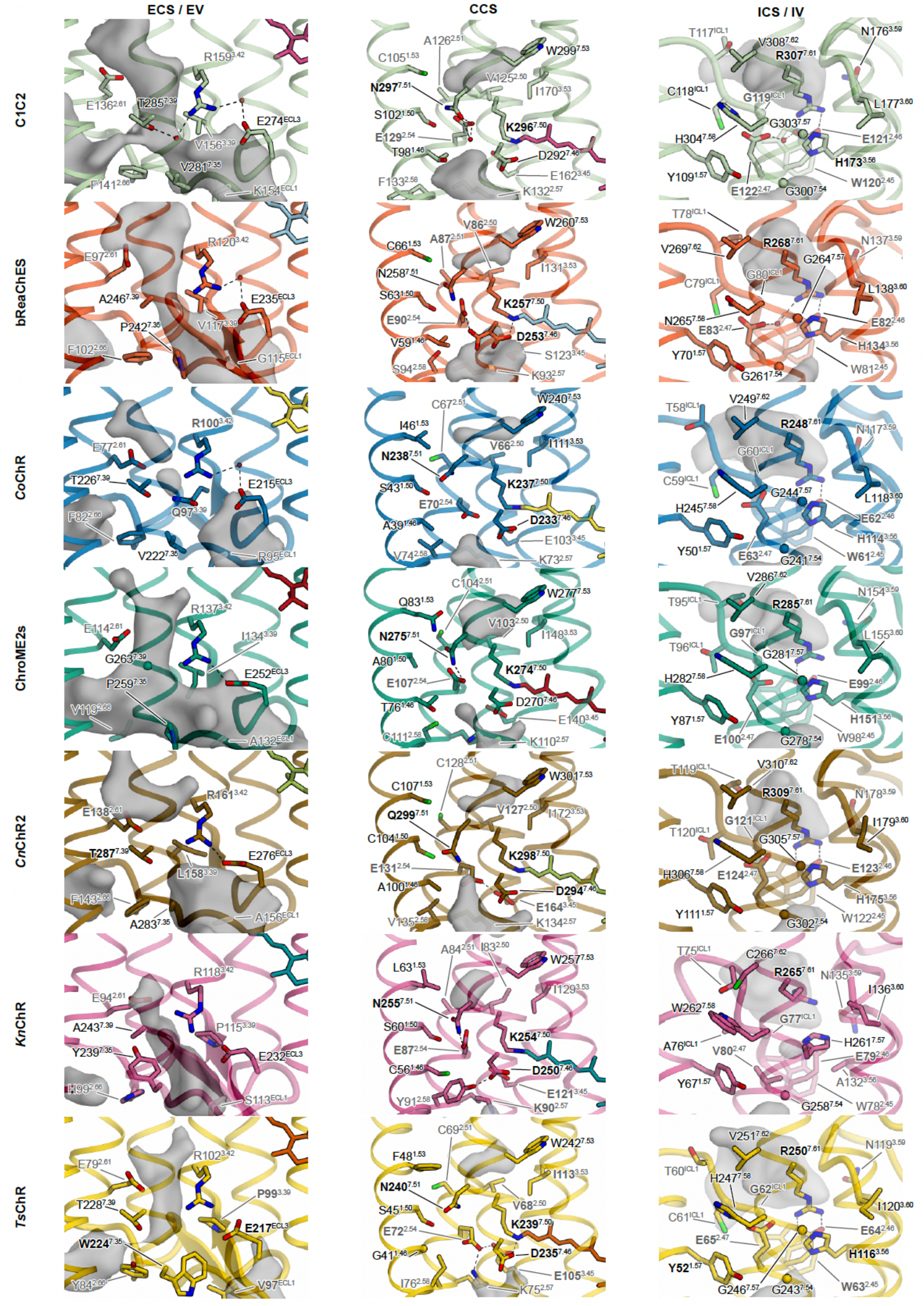
Cavity-lining residues in seven canonical dimeric cation channelrhodopsins. Each row shows one CCR. From left to right, the columns show the extracellular constriction or vestibule (ECS/EV), central constriction (CCS) and intracellular constriction or vestibule (ICS/IV). Gray surfaces delineate calculated cavities. Sticks show selected residues and retinal where visible. The corresponding residue comparison is shown in Figure 5B.

**Figure S10.**
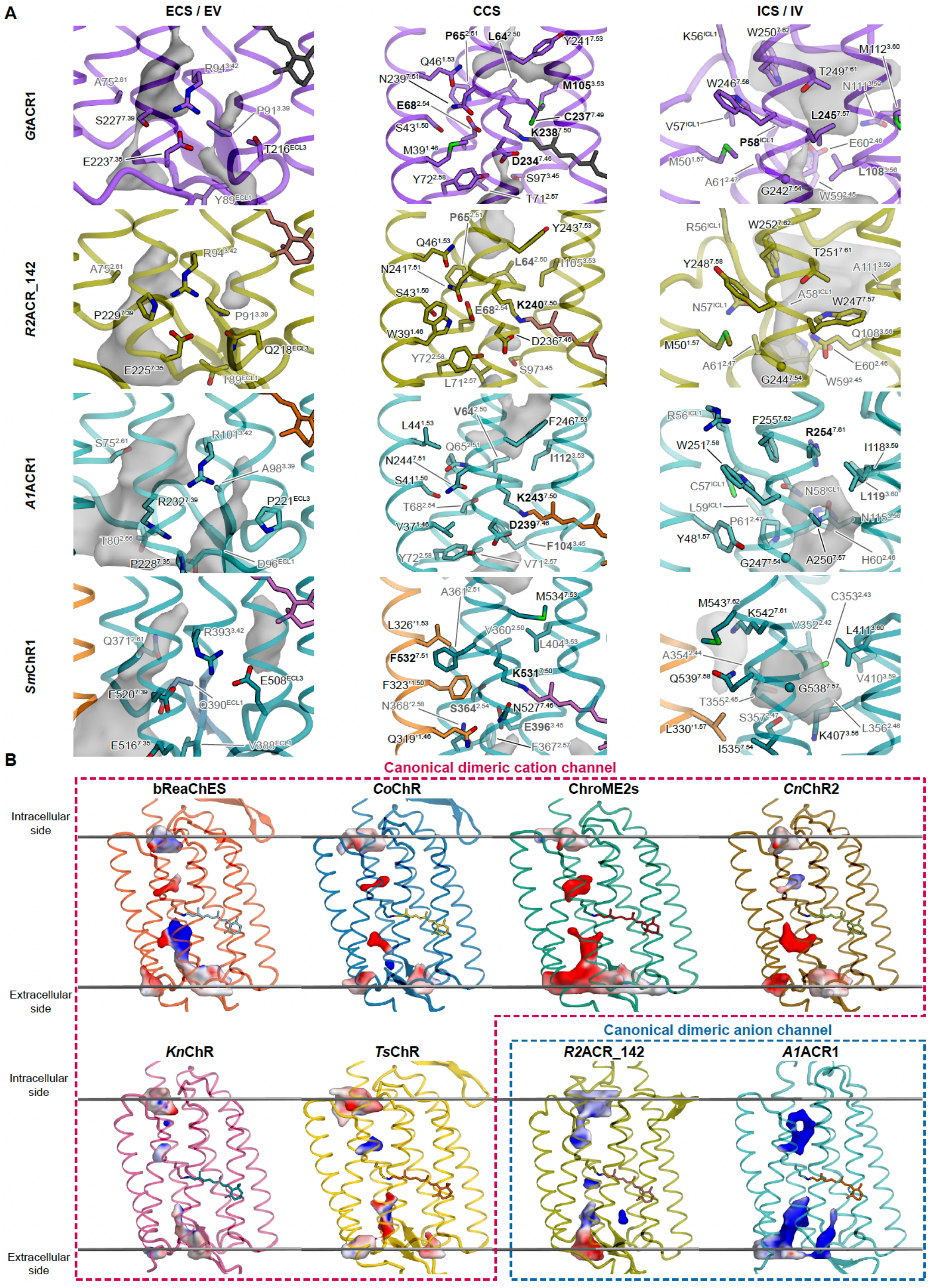
Cavity-lining residues in ACRs and *Sm*ChR1 and electrostatic potentials in eight ChRs. (**A**) Extracellular, central and intracellular pathway regions in *Gt*ACR1, *R2*ACR_142, *A1*ACR1 and the TM1-swapped CCR *Sm*ChR1. Cavity surfaces are gray and selected residues are shown as sticks. **(B)** Electrostatic potentials on calculated cavity surfaces in six CCRs and two ACRs. Red denotes negative potential and blue denotes positive potential (−15 to +15 kT/e). Horizontal lines indicate the membrane boundaries. C1C2, *Gt*ACR1 and *Sm*ChR1 are shown in Figure 5D.

## References

1. Sineshchekov, O.A., Jung, K.-H., and Spudich, J.L. (2002). Two rhodopsins mediate phototaxis to low– and high-intensity light in Chlamydomonas reinhardtii. Proc. Natl. Acad. Sci. USA 99, 8689–8694. 10.1073/pnas.122243399.

2. Nagel, G., Ollig, D., Fuhrmann, M., Kateriya, S., Musti, A.M., Bamberg, E., and Hegemann, P. (2002). Channelrhodopsin-1: a light-gated proton channel in green algae. Science 296, 2395–2398. 10.1126/science.1072068.

3. Nagel, G., Szellas, T., Huhn, W., Kateriya, S., Adeishvili, N., Berthold, P., Ollig, D., Hegemann, P., and Bamberg, E. (2003). Channelrhodopsin-2, a directly light-gated cation-selective membrane channel. Proc. Natl. Acad. Sci. USA 100, 13940–13945. 10.1073/pnas.1936192100.

4. Boyden, E.S., Zhang, F., Bamberg, E., Nagel, G., and Deisseroth, K. (2005). Millisecond-timescale, genetically targeted optical control of neural activity. Nat. Neurosci. 8, 1263–1268. 10.1038/nn1525.

5. Deisseroth, K., and Hegemann, P. (2017). The form and function of channelrhodopsin. Science 357, eaan5544. 10.1126/science.aan5544.

6. Kato, H.E. (2021). Structure–Function Relationship of Channelrhodopsins. In Optogenetics (Springer), pp. 35–53. 10.1007/978-981-15-8763-4_3.

7. Nagel, G., Brauner, M., Liewald, J.F., Adeishvili, N., Bamberg, E., and Gottschalk, A. (2005). Light activation of channelrhodopsin-2 in excitable cells of Caenorhabditis elegans triggers rapid behavioral responses. Curr. Biol. 15, 2279–2284. 10.1016/j.cub.2005.11.032.

8. Lin, J.Y., Lin, M.Z., Steinbach, P., and Tsien, R.Y. (2009). Characterization of engineered channelrhodopsin variants with improved properties and kinetics. Biophys. J. 96, 1803–1814. 10.1016/j.bpj.2008.11.034.

9. Kato, H.E., Zhang, F., Yizhar, O., Ramakrishnan, C., Nishizawa, T., Hirata, K., Ito, J., Aita, Y., Tsukazaki, T., Hayashi, S., et al. (2012). Crystal structure of the channelrhodopsin light-gated cation channel. Nature 482, 369–374. 10.1038/nature10870.

10. Nabavi, S., Fox, R., Proulx, C.D., Lin, J.Y., Tsien, R.Y., and Malinow, R. (2014). Engineering a memory with LTD and LTP. Nature 511, 348–352. 10.1038/nature13294.

11. Lin, J.Y., Knutsen, P.M., Muller, A., Kleinfeld, D., and Tsien, R.Y. (2013). ReaChR: a red-shifted variant of channelrhodopsin enables deep transcranial optogenetic excitation. Nat. Neurosci. 16, 1499–1508. 10.1038/nn.3502.

12. Rajasethupathy, P., Sankaran, S., Marshel, J.H., Kim, C.K., Ferenczi, E., Lee, S.Y., Berndt, A., Ramakrishnan, C., Jaffe, A., Lo, M., et al. (2015). Projections from neocortex mediate top-down control of memory retrieval. Nature 526, 653–659. 10.1038/nature15389.

13. Klapoetke, N.C., Murata, Y., Kim, S.S., Pulver, S.R., Birdsey-Benson, A., Cho, Y.K., Morimoto, T.K., Chuong, A.S., Carpenter, E.J., Tian, Z., et al. (2014). Independent optical excitation of distinct neural populations. Nat. Methods 11, 338–346. 10.1038/nmeth.2836.

14. Shemesh, O.A., Tanese, D., Zampini, V., Linghu, C., Piatkevich, K., Ronzitti, E., Papagiakoumou, E., Boyden, E.S., and Emiliani, V. (2017). Temporally precise single-cell-resolution optogenetics. Nat. Neurosci. 20, 1796–1806. 10.1038/s41593-017-0018-8.

15. Mardinly, A.R., Oldenburg, I.A., Pégard, N.C., Sridharan, S., Lyall, E.H., Chesnov, K., Brohawn, S.G., Waller, L., and Adesnik, H. (2018). Precise multimodal optical control of neural ensemble activity. Nat. Neurosci. 21, 881–893. 10.1038/s41593-018-0139-8.

16. Sridharan, S., Gajowa, M.A., Ogando, M.B., Jagadisan, U.K., Abdeladim, L., Sadahiro, M., Bounds, H.A., Hendricks, W.D., Turney, T.S., Tayler, I., et al. (2022). High-performance microbial opsins for spatially and temporally precise perturbations of large neuronal networks. Neuron 110, 1139–1155.e6. 10.1016/j.neuron.2022.01.008.

17. Sahel, J.-A., Boulanger-Scemama, E., Pagot, C., Arleo, A., Galluppi, F., Martel, J.N., Esposti, S.D., Delaux, A., de Saint Aubert, J.-B., de Montleau, C., et al. (2021). Partial recovery of visual function in a blind patient after optogenetic therapy. Nat. Med. 27, 1223–1229. 10.1038/s41591-021-01351-4.

18. Marshel, J.H., Kim, Y.S., Machado, T.A., Quirin, S., Benson, B., Kadmon, J., Raja, C., Chibukhchyan, A., Ramakrishnan, C., Inoue, M., et al. (2019). Cortical layer-specific critical dynamics triggering perception. Science 365, eaaw5202. 10.1126/science.aaw5202.

19. Chen, R., Gore, F., Nguyen, Q.-A., Ramakrishnan, C., Patel, S., Kim, S.H., Raffiee, M., Kim, Y.S., Hsueh, B., Krook-Magnusson, E., et al. (2021). Deep brain optogenetics without intracranial surgery. Nat. Biotechnol. 39, 161–164. 10.1038/s41587-020-0679-9.

20. Wietek, J., Wiegert, J.S., Adeishvili, N., Schneider, F., Watanabe, H., Tsunoda, S.P., Vogt, A., Elstner, M., Oertner, T.G., and Hegemann, P. (2014). Conversion of channelrhodopsin into a light-gated chloride channel. Science 344, 409–412. 10.1126/science.1249375.

21. Berndt, A., Lee, S.Y., Ramakrishnan, C., and Deisseroth, K. (2014). Structure-guided transformation of channelrhodopsin into a light-activated chloride channel. Science 344, 420–424. 10.1126/science.1252367.

22. Wietek, J., Beltramo, R., Scanziani, M., Hegemann, P., Oertner, T.G., and Wiegert, J.S. (2015). An improved chloride-conducting channelrhodopsin for light-induced inhibition of neuronal activity in vivo. Sci. Rep. 5, 14807. 10.1038/srep14807.

23. Berndt, A., Lee, S.Y., Wietek, J., Ramakrishnan, C., Steinberg, E.E., Rashid, A.J., Kim, H., Park, S., Santoro, A., Frankland, P.W., et al. (2016). Structural foundations of optogenetics: Determinants of channelrhodopsin ion selectivity. Proc. Natl. Acad. Sci. USA 113, 822–829. 10.1073/pnas.1523341113.

24. Govorunova, E.G., Sineshchekov, O.A., Janz, R., Liu, X., and Spudich, J.L. (2015). Natural light-gated anion channels: A family of microbial rhodopsins for advanced optogenetics. Science 349, 647–650. 10.1126/science.aaa7484.

25. Govorunova, E.G., Gou, Y., Sineshchekov, O.A., Li, H., Lu, X., Wang, Y., Brown, L.S., St-Pierre, F., Xue, M., and Spudich, J.L. (2022). Kalium channelrhodopsins are natural light-gated potassium channels that mediate optogenetic inhibition. Nat. Neurosci. 25, 967–974. 10.1038/s41593-022-01094-6.

26. Kato, H.E., Kamiya, M., Sugo, S., Ito, J., Taniguchi, R., Orito, A., Hirata, K., Inutsuka, A., Yamanaka, A., Maturana, A.D., et al. (2015). Atomistic design of microbial opsin-based blue-shifted optogenetics tools. Nat. Commun. 6, 7177. 10.1038/ncomms8177.

27. Fan, L.Z., Kim, D.K., Jennings, J.H., Tian, H., Wang, P.Y., Ramakrishnan, C., Randles, S., Sun, Y., Thadhani, E., Kim, Y.S., et al. (2023). All-optical physiology resolves a synaptic basis for behavioral timescale plasticity. Cell 186, 543–559.e19. 10.1016/j.cell.2022.12.035.

28. Volkov, O., Kovalev, K., Polovinkin, V., Borshchevskiy, V., Bamann, C., Astashkin, R., Marin, E., Popov, A., Balandin, T., Willbold, D., et al. (2017). Structural insights into ion conduction by channelrhodopsin 2. Science 358, eaan8862. 10.1126/science.aan8862.

29. Kato, H.E., Kim, Y.S., Paggi, J.M., Evans, K.E., Allen, W.E., Richardson, C., Inoue, K., Ito, S., Ramakrishnan, C., Fenno, L.E., et al. (2018). Structural mechanisms of selectivity and gating in anion channelrhodopsins. Nature 561, 349–354. 10.1038/s41586-018-0504-5.

30. Kim, Y.S., Kato, H.E., Yamashita, K., Ito, S., Inoue, K., Ramakrishnan, C., Fenno, L.E., Evans, K.E., Paggi, J.M., Dror, R.O., et al. (2018). Crystal structure of the natural anion-conducting channelrhodopsin *Gt*ACR1. Nature 561, 343–348. 10.1038/s41586-018-0511-6.

31. Oda, K., Vierock, J., Oishi, S., Rodriguez-Rozada, S., Taniguchi, R., Yamashita, K., Wiegert, J.S., Nishizawa, T., Hegemann, P., and Nureki, O. (2018). Crystal structure of the red light-activated channelrhodopsin Chrimson. Nat. Commun. 9, 3949. 10.1038/s41467-018-06421-9.

32. Li, H., Huang, C.-Y., Govorunova, E.G., Schafer, C.T., Sineshchekov, O.A., Wang, M., Zheng, L., and Spudich, J.L. (2019). Crystal structure of a natural light-gated anion channelrhodopsin. eLife 8, e41741. 10.7554/elife.41741.

33. Kishi, K.E., Kim, Y.S., Fukuda, M., Inoue, M., Kusakizako, T., Wang, P.Y., Ramakrishnan, C., Byrne, E.F.X., Thadhani, E., Paggi, J.M., et al. (2022). Structural basis for channel conduction in the pump-like channelrhodopsin ChRmine. Cell 185, 672–689.e23. 10.1016/j.cell.2022.01.007.

34. Tucker, K., Sridharan, S., Adesnik, H., and Brohawn, S.G. (2022). Cryo-EM structures of the channelrhodopsin ChRmine in lipid nanodiscs. Nat. Commun. 13, 4842. 10.1038/s41467-022-32441-7.

35. Tajima, S., Kim, Y.S., Fukuda, M., Jo, Y., Wang, P.Y., Paggi, J.M., Inoue, M., Byrne, E.F.X., Kishi, K.E., Nakamura, S., et al. (2023). Structural basis for ion selectivity in potassium-selective channelrhodopsins. Cell 186, 4325–4344.e26. 10.1016/j.cell.2023.08.009.

36. Takeno, Y., Tajima, S., Kim, S., Tsujimura, M., Ito, Y., Sugiura, M., Yamashita, Y., Kishi, K.E., Fukuda, M., Nakamura, S., et al. (2025). Structural basis for color tuning and passive ion conductance in red-shifted pump-fold channelrhodopsin ChR024. Preprint at bioRxiv. 10.1101/2025.09.16.675330.

37. Zhang, C., Ma, J., Fukuda, M., Lin, Y., Zhu, M., Duan, X., Zhou, L., Zettner, M., Yang, S., Wang, Y., et al. (2026). The dark side of channelrhodopsins: intrinsic ion conductance of apo-opsins. Preprint at Research Square. 10.21203/rs.3.rs-9039624/v1.

38. Nakamura, S., Fukuda, M., Tajima, S., Kishi, K.E., Kusakizako, T., Liu, K., Uemura, T., Nomura, N., Nureki, O., Iwata, S., et al. (2026). High-resolution cryo-EM structures reveal environment-dependent local structural differences in the cation channelrhodopsin C1C2. Biophys. Physicobiol. 23, e230039. 10.2142/biophysico.bppb-v23.0039.

39. Hidber, F.S., Tajima, S., Kishi, K.E., Nishimura, Y., Yoshizawa, S., Deupi, X., and Kato, H.E. (2026). A generic residue-numbering system for microbial rhodopsins. npj Struct. Biol. 1, 4. 10.1038/s44511-026-00004-w.

40. Kato, H.E., and Nureki, O. (2013). Crystal structure of channelrhodopsin, a light-gated cation channel – all cations lead through the monomer. Biophysics 9, 57–61. 10.2142/biophysics.9.57.

41. Tsujimura, M., and Ishikita, H. (2020). Insights into the Protein Functions and Absorption Wavelengths of Microbial Rhodopsins. J. Phys. Chem. B 124, 11819–11826. 10.1021/acs.jpcb.0c08910.

42. Ernst, O.P., Lodowski, D.T., Elstner, M., Hegemann, P., Brown, L.S., and Kandori, H. (2014). Microbial and Animal Rhodopsins: Structures, Functions, and Molecular Mechanisms. Chem. Rev. 114, 126–163. 10.1021/cr4003769.

43. Wang, Y.Z., Natsume, K., Tanaka, T., Hososhima, S., Tashiro, R., Sano, F.K., Akasaka, H., Tsunoda, S.P., Shihoya, W., Kandori, H., et al. (2025). Cryo-EM structure of a blue-shifted channelrhodopsin from *Klebsormidium nitens*. Nat. Commun. 16, 5297. 10.1038/s41467-025-59299-9.

44. Inoue, K., Del Carmen Marín, M., Tomida, S., Nakamura, R., Nakajima, Y., Olivucci, M., and Kandori, H. (2019). Red-shifting mutation of light-driven sodium-pump rhodopsin. Nat. Commun. 10, 1993. 10.1038/s41467-019-10000-x.

45. Govorunova, E.G., Sineshchekov, O.A., Li, H., Wang, Y., Brown, L.S., and Spudich, J.L. (2020). RubyACRs, nonalgal anion channelrhodopsins with highly red-shifted absorption. Proc. Natl. Acad. Sci. USA 117, 22833–22840. 10.1073/pnas.2005981117.

46. Takaramoto, S., Zhao, C., Karasuyama, M., Schulz, F., Watanabe, M., Kawasaki, Y., Nagata, T., Konno, M., Morimoto, N., Fukuda, M., et al. (2025). Functional characterization of red-shifted rhodopsin channels from giant viruses explored by a machine-learning model for long-wavelength optogenetics. Preprint at bioRxiv. 10.1101/2025.09.16.676488.

47. Kishi, K.E., and Kato, H.E. (2023). Pump-like channelrhodopsins: Not just bridging the gap between ion pumps and ion channels. Curr. Opin. Struct. Biol. 79, 102562. 10.1016/j.sbi.2023.102562.

48. Sugiyama, Y., Wang, H., Hikima, T., Sato, M., Kuroda, J., Takahashi, T., Ishizuka, T., and Yawo, H. (2009). Photocurrent attenuation by a single polar-to-nonpolar point mutation of channelrhodopsin-2. Photochem. Photobiol. Sci. 8, 328–336. 10.1039/b815762f.

49. Vierock, J., Grimm, C., Nitzan, N., and Hegemann, P. (2017). Molecular determinants of proton selectivity and gating in the red-light activated channelrhodopsin Chrimson. Sci. Rep. 7, 9928. 10.1038/s41598-017-09600-8.

50. Eisenhauer, K., Kuhne, J., Ritter, E., Berndt, A., Wolf, S., Freier, E., Bartl, F., Hegemann, P., and Gerwert, K. (2012). In channelrhodopsin-2 Glu-90 is crucial for ion selectivity and is deprotonated during the photocycle. J. Biol. Chem. 287, 6904–6911. 10.1074/jbc.m111.327700.

51. Fernandez Lahore, R.G., Pampaloni, N.P., Schiewer, E., Heim, M.-M., Tillert, L., Vierock, J., Oppermann, J., Walther, J., Schmitz, D., Owald, D., et al. (2022). Calcium-permeable channelrhodopsins for the photocontrol of calcium signalling. Nat. Commun. 13, 7844. 10.1038/s41467-022-35373-4.

52. Wietek, J., Rodriguez-Rozada, S., Tutas, J., Tenedini, F., Grimm, C., Oertner, T.G., Soba, P., Hegemann, P., and Wiegert, J.S. (2017). Anion-conducting channelrhodopsins with tuned spectra and modified kinetics engineered for optogenetic manipulation of behavior. Sci. Rep. 7, 14957. 10.1038/s41598-017-14330-y.

53. Hanson, M.A., Cherezov, V., Griffith, M.T., Roth, C.B., Jaakola, V.-P., Chien, E.Y.T., Velasquez, J., Kuhn, P., and Stevens, R.C. (2008). A specific cholesterol binding site is established by the 2.8 A structure of the human beta2-adrenergic receptor. Structure 16, 897–905. 10.1016/j.str.2008.05.001.

54. Yen, H.-Y., Hoi, K.K., Liko, I., Hedger, G., Horrell, M.R., Song, W., Wu, D., Heine, P., Warne, T., Lee, Y., et al. (2018). PtdIns(4,5)P₂ stabilizes active states of GPCRs and enhances selectivity of G-protein coupling. Nature 559, 423–427. 10.1038/s41586-018-0325-6.

55. Sejdiu, B.I., and Tieleman, D.P. (2020). Lipid-Protein Interactions Are a Unique Property and Defining Feature of G Protein-Coupled Receptors. Biophys. J. 118, 1887–1900. 10.1016/j.bpj.2020.03.008.

56. Joshi, M.K., Dracheva, S., Mukhopadhyay, A.K., Bose, S., and Hendler, R.W. (1998). Importance of specific native lipids in controlling the photocycle of bacteriorhodopsin. Biochemistry 37, 14463–14470. 10.1021/bi980965j.

57. Wang, Z., Bai, J., and Xu, Y. (2008). The effect of charged lipids on bacteriorhodopsin membrane reconstitution and its photochemical activities. Biochem. Biophys. Res. Commun. 371, 814–817. 10.1016/j.bbrc.2008.04.141.

58. Lindholm, L., Ariöz, C., Jawurek, M., Liebau, J., Mäler, L., Wieslander, Å., von Ballmoos, C., and Barth, A. (2015). Effect of lipid bilayer properties on the photocycle of green proteorhodopsin. Biochim. Biophys. Acta 1847, 698–708. 10.1016/j.bbabio.2015.04.011.

59. Li, H., Sineshchekov, O.A., Wu, G., and Spudich, J.L. (2016). In Vitro Activity of a Purified Natural Anion Channelrhodopsin. J. Biol. Chem. 291, 25319–25325. 10.1074/jbc.c116.760041.

60. Liao, M., Cao, E., Julius, D., and Cheng, Y. (2013). Structure of the TRPV1 ion channel determined by electron cryo-microscopy. Nature 504, 107–112. 10.1038/nature12822.

61. Singh, A.K., Saotome, K., and Sobolevsky, A.I. (2017). Swapping of transmembrane domains in the epithelial calcium channel TRPV6. Sci. Rep. 7, 10669. 10.1038/s41598-017-10993-9.

62. Zubcevic, L., Le, S., Yang, H., and Lee, S.-Y. (2018). Conformational plasticity in the selectivity filter of the TRPV2 ion channel. Nat. Struct. Mol. Biol. 25, 405–415. 10.1038/s41594-018-0059-z.

63. Benndorf, K., Schmauder, R., and Hegemann, P. (2026). Unitary currents through K⁺ selective channelrhodopsins reveal multiple conductance states within an activated state complex. Proc. Natl. Acad. Sci. USA 123, e2604725123. 10.1073/pnas.2604725123.

64. Strauss, M., Hofhaus, G., Schröder, R.R., and Kühlbrandt, W. (2008). Dimer ribbons of ATP synthase shape the inner mitochondrial membrane. EMBO J. 27, 1154–1160. 10.1038/emboj.2008.35.

65. Davies, K.M., Anselmi, C., Wittig, I., Faraldo-Gómez, J.D., and Kühlbrandt, W. (2012). Structure of the yeast F1Fo-ATP synthase dimer and its role in shaping the mitochondrial cristae. Proc. Natl. Acad. Sci. USA 109, 13602–13607. 10.1073/pnas.1204593109.

66. Blum, T.B., Hahn, A., Meier, T., Davies, K.M., and Kühlbrandt, W. (2019). Dimers of mitochondrial ATP synthase induce membrane curvature and self-assemble into rows. Proc. Natl. Acad. Sci. USA 116, 4250–4255. 10.1073/pnas.1816556116.

67. Hososhima, S., Kandori, H., and Tsunoda, S.P. (2021). Ion transport activity and optogenetics capability of light-driven Na^+^-pump KR2. PLoS ONE 16, e0256728. 10.1371/journal.pone.0256728.

68. Hososhima, S., Kandori, H., and Tsunoda, S.P. (2021). Ion transport activity and optogenetics capability of light-driven Na^+^-pump KR2 [dataset]. figshare. 10.6084/m9.figshare.16417236.v1.

69. Kawate, T., and Gouaux, E. (2006). Fluorescence-detection size-exclusion chromatography for precrystallization screening of integral membrane proteins. Structure 14, 673–681. 10.1016/j.str.2006.01.013.

70. Punjani, A., Rubinstein, J.L., Fleet, D.J., and Brubaker, M.A. (2017). cryoSPARC: algorithms for rapid unsupervised cryo-EM structure determination. Nat. Methods 14, 290–296. 10.1038/nmeth.4169.

71. Bepler, T., Morin, A., Rapp, M., Brasch, J., Shapiro, L., Noble, A.J., and Berger, B. (2019). Positive-unlabeled convolutional neural networks for particle picking in cryo-electron micrographs. Nat. Methods 16, 1153–1160. 10.1038/s41592-019-0575-8.

72. Jumper, J., Evans, R., Pritzel, A., Green, T., Figurnov, M., Ronneberger, O., Tunyasuvunakool, K., Bates, R., Žídek, A., Potapenko, A., et al. (2021). Highly accurate protein structure prediction with AlphaFold. Nature 596, 583–589. 10.1038/s41586-021-03819-2.

73. Emsley, P., Lohkamp, B., Scott, W.G., and Cowtan, K. (2010). Features and development of Coot. Acta Crystallogr. D Biol. Crystallogr. 66, 486–501. 10.1107/s0907444910007493.

74. Yamashita, K., Palmer, C.M., Burnley, T., and Murshudov, G.N. (2021). Cryo-EM single-particle structure refinement and map calculation using Servalcat. Acta Crystallogr. D Struct. Biol. 77, 1282–1291. 10.1107/s2059798321009475.

75. Williams, C.J., Headd, J.J., Moriarty, N.W., Prisant, M.G., Videau, L.L., Deis, L.N., Verma, V., Keedy, D.A., Hintze, B.J., Chen, V.B., et al. (2018). MolProbity: More and better reference data for improved all-atom structure validation. Protein Sci. 27, 293–315. 10.1002/pro.3330.

76. Pettersen, E.F., Goddard, T.D., Huang, C.C., Couch, G.S., Greenblatt, D.M., Meng, E.C., and Ferrin, T.E. (2004). UCSF Chimera—a visualization system for exploratory research and analysis. J. Comput. Chem. 25, 1605–1612. 10.1002/jcc.20084.

77. Pettersen, E.F., Goddard, T.D., Huang, C.C., Meng, E.C., Couch, G.S., Croll, T.I., Morris, J.H., and Ferrin, T.E. (2021). UCSF ChimeraX: Structure visualization for researchers, educators, and developers. Protein Sci. 30, 70–82. 10.1002/pro.3943.

78. Ishitani, R. (2026). CueMol3: combining a web-based GUI with a native engine for high-performance molecular visualization. Preprint at ChemRxiv. 10.26434/chemrxiv.15012002/v2.

79. Lomize, A.L., Todd, S.C., and Pogozheva, I.D. (2022). Spatial arrangement of proteins in planar and curved membranes by PPM 3.0. Protein Sci. 31, 209–220. 10.1002/pro.4219.

80. Abramson, J., Adler, J., Dunger, J., Evans, R., Green, T., Pritzel, A., Ronneberger, O., Willmore, L., Ballard, A.J., Bambrick, J., et al. (2024). Accurate structure prediction of biomolecular interactions with AlphaFold 3. Nature 630, 493–500. 10.1038/s41586-024-07487-w.

81. Katoh, K., and Standley, D.M. (2013). MAFFT multiple sequence alignment software version 7: improvements in performance and usability. Mol. Biol. Evol. 30, 772–780. 10.1093/molbev/mst010.

82. Wong, T.K.F., Ly-Trong, N., Ren, H., Demotte, P., Baños, H., Roger, A.J., Susko, E., Bielow, C., De Maio, N., Goldman, N., et al. (2026). IQ-TREE 3: phylogenomic inference software using complex evolutionary models. Mol. Biol. Evol. 43, msag117. 10.1093/molbev/msag117.

83. Hoang, D.T., Chernomor, O., von Haeseler, A., Minh, B.Q., and Vinh, L.S. (2018). UFBoot2: Improving the Ultrafast Bootstrap Approximation. Mol. Biol. Evol. 35, 518–522. 10.1093/molbev/msx281.

84. Letunic, I., and Bork, P. (2024). Interactive Tree of Life (iTOL) v6: recent updates to the phylogenetic tree display and annotation tool. Nucleic Acids Res. 52, W78–W82. 10.1093/nar/gkae268.

85. Zhang, C., Shine, M., Pyle, A.M., and Zhang, Y. (2022). US-align: universal structure alignments of proteins, nucleic acids, and macromolecular complexes. Nat. Methods 19, 1109–1115. 10.1038/s41592-022-01585-1.

86. Ko, L.-N., Lim, G.Z., Chen, J.-C., Ko, T., Li, G.-Y., and Yang, C.-S. (2025). Rhodopsin from *Haloquadratum walsbyi* is a light-driven magnesium transporter. Nat. Commun. 16, 4472. 10.1038/s41467-025-59795-y.

87. Tusnády, G.E., and Gerdán, C. (2025). TmDet 4.0: determining membrane orientation of transmembrane proteins from 3D structure. Nucleic Acids Res. 53, W542–W546. 10.1093/nar/gkaf338.

88. Ho, B.K., and Gruswitz, F. (2008). HOLLOW: generating accurate representations of channel and interior surfaces in molecular structures. BMC Struct. Biol. 8, 49. 10.1186/1472-6807-8-49.

