## Supplementary material for "A comparative structural framework for channelrhodopsin assembly and functional tuning": Table S1

**Table S1** Cryo-EM data collection, refinement and validation statistics

| | *C1C2<br>Fab-bound<br>(Fab-included)<br>PDB 47VY<br>EMD-84889 | bReaChES<br>Fab-bound<br>(channel-focused)<br>PDB 44JM<br>EMD-82643 | *Co*ChR<br>Fab-bound<br>(channel-focused)<br>PDB 44JN<br>EMD-82644 | ChroME2s<br>Fab-bound<br>(channel-focused)<br>PDB 44JO<br>EMD-82645 | *Cn*ChR2<br>Fab-bound<br>(channel-focused)<br>PDB 44JP<br>EMD-82646 | *Kn*ChR<br>Fab-bound<br>(channel-focused)<br>PDB 44JQ<br>EMD-82647 | *Ts*ChR<br>Fab-bound<br>(channel-focused)<br>PDB 44JR<br>EMD-82648 | *Gt*ACR1<br>Fab-bound<br>(channel-focused)<br>PDB 49CY<br>EMD-85807 | *R2*ACR_142<br>Fab-bound<br>(channel-focused)<br>PDB 44JS<br>EMD-82649 | *A1*ACR1<br>Fab-bound<br>(channel-focused)<br>PDB 44JT<br>EMD-82650 | *Sm*ChR1<br>PDB 49CZ<br>EMD-85808 |
|---|---|---|---|---|---|---|---|---|---|---|---|
| **Data collection and processing** | | | | | | | | | | | |
| Magnification | 105,000 | 105,000 | 105,000 | 105,000 | 105,000 | 105,000 | 105,000 | 105,000 | 105,000 | 105,000 | 105,000 |
| Voltage (kV) | 300 | 300 | 300 | 300 | 300 | 300 | 300 | 300 | 300 | 300 | 300 |
| Electron exposure ($e^-$/$Å^2$) | 47.0 / 51.7 | 51.0 / 49.0 | 49.0 | 50.0 | 50.0 | 48.0 / 50.0 | 50.0 | 54.7 | 50.0 | 48.0 / 50.0 | 56.5 |
| Defocus range (μm, magnitude) | −0.8 to −1.6 | −0.8 to −1.6 | −0.8 to −1.6 | −0.8 to −1.6 | −0.8 to −1.6 | −0.8 to −1.6 | −0.8 to −1.6 | −0.8 to −1.6 | −0.8 to −1.6 | −0.8 to −1.6 | −0.8 to −1.6 |
| Pixel size (Å/pixel) | 0.83 | 0.83 | 0.83 | 0.83 | 0.83 | 0.83 | 0.83 | 0.83 | 0.83 | 0.83 | 0.83 |
| Symmetry imposed | C1 | C2 | C2 | C2 | C2 | C2 | C2 | C2 | C2 | C2 | C2 |
| Total micrographs (no.) | 25,908 | 6,894 | 3,861 | 8,496 | 6,657 | 15,225 | 4,950 | 2,755 | 14,277 | 15,587 | 12,362 |
| Final particle images (no.) | 551,758 | 915,724 | 406,124 | 374,980 | 236,313 | 56,023 | 111,998 | 203,759 | 241,718 | 293,343 | 175,542 |
| Map resolution (Å) | 2.55 | 2.27 | 2.41 | 2.69 | 3.00 | 3.03 | 2.84 | 2.49 | 2.73 | 2.76 | 2.81 |
| FSC threshold | 0.143 | 0.143 | 0.143 | 0.143 | 0.143 | 0.143 | 0.143 | 0.143 | 0.143 | 0.143 | 0.143 |
| Map sharpening B factor ($Å^2$) | 99.8 | 95.0 | 103.8 | 128.9 | 130.3 | 96.4 | 88.3 | 89.8 | 111.7 | 118.5 | 99.8 |
| **Refinement** | | | | | | | | | | | |
| Initial model used (PDB code) | 3UG9 | AlphaFold | AlphaFold | AlphaFold | AlphaFold | AlphaFold | AlphaFold | 6CSM | AlphaFold | AlphaFold | AlphaFold |
| Model composition<br>(Number of modeled atoms) | | | | | | | | | | | |
| Protein | 7,679 | 2,143 | 2,166 | 1,960 | 1,960 | 1,904 | 2,088 | 2,043 | 2,061 | 2,107 | 1,988 |
| Retinal | 40 | 20 | 20 | 20 | 20 | 20 | 20 | 20 | 20 | 20 | 20 |
| Lipids | 860 | 502 | 425 | 497 | 341 | 288 | 391 | 416 | 325 | 445 | 294 |
| Waters | 178 | 83 | 64 | 37 | 10 | 2 | 3 | 27 | 8 | 19 | 11 |
| Glycans | 42 | 0 | 0 | 0 | 0 | 0 | 0 | 0 | 0 | 0 | 0 |
| *B* factors ($Å^2$) | | | | | | | | | | | |
| Protein | 145.8 | 97.0 | 96.1 | 111.1 | 117.5 | 81.3 | 81.9 | 77.6 | 99.6 | 97.8 | 103.7 |
| Retinal | 86.4 | 87.4 | 86.8 | 117.1 | 113.9 | 63.8 | 71.7 | 70.9 | 84.4 | 95.7 | 80.2 |
| Lipids | 162.4 | 153.8 | 156.2 | 188.4 | 157.4 | 115.9 | 93.1 | 132.4 | 147.5 | 154.5 | 134.5 |
| Water | 107.2 | 104.3 | 99.1 | 117.5 | 97.8 | 72.4 | 59.6 | 82.9 | 94.8 | 88.6 | 81.8 |
| Glycans | 160.0 | - | - | - | - | - | - | - | - | - | - |
| R.m.s. deviations | | | | | | | | | | | |
| Bond lengths (Å) | 0.012 | 0.013 | 0.012 | 0.014 | 0.013 | 0.012 | 0.012 | 0.012 | 0.012 | 0.012 | 0.012 |
| Bond angles (°) | 1.527 | 1.863 | 1.941 | 1.932 | 1.909 | 1.870 | 1.885 | 1.845 | 1.876 | 1.893 | 2.184 |
| Validation | | | | | | | | | | | |
| MolProbity score | 1.59 | 1.22 | 1.31 | 1.06 | 1.52 | 1.28 | 1.38 | 1.48 | 1.54 | 1.24 | 1.41 |
| Clashscore | 5.96 | 2.48 | 2.18 | 0.95 | 1.22 | 1.75 | 2.26 | 3.11 | 1.90 | 1.01 | 0.72 |
| Poor rotamers (%) | 2.13 | 1.79 | 2.58 | 1.42 | 4.88 | 2.05 | 1.81 | 1.77 | 5.91 | 3.08 | 3.81 |
| Ramachandran plot | | | | | | | | | | | |
| Favored (%) | 97.94 | 98.50 | 98.50 | 97.08 | 97.10 | 97.44 | 96.92 | 96.89 | 98.47 | 97.67 | 96.40 |
| Allowed (%) | 2.06 | 1.50 | 1.50 | 2.92 | 2.90 | 2.56 | 3.08 | 3.11 | 1.53 | 2.33 | 3.60 |
| Disallowed (%) | 0 | 0 | 0 | 0 | 0 | 0 | 0 | 0 | 0 | 0 | 0 |

* The C1C2–Fab structure without imposed symmetry (PDB 47VY) was obtained from the same cryo-EM dataset as the channel-focused structure (PDB 45SO) reported by Nakamura *et al*. (2026; doi:10.2142/biophysico.bppb-v23.0039).

Numbers of modeled atoms are given per asymmetric unit.
